# Even better? How community structure matters for ecosystem functioning

**DOI:** 10.64898/2026.12.16.772532

**Authors:** Joe Wan, Jasper van Ruijven, Iris Hordijk

**Affiliations:** Institute of Biology, University of Graz, Graz, Austria; Forest Ecology and Forest Management Group, Wageningen University & Research, Wageningen, Netherlands

**Keywords:** biodiversity–ecosystem functioning, coexistence theory, community structure, complementarity, evenness, mass-ratio, productivity, selection

## Abstract

We argue that evenness, long neglected in favor of richness, can play an expanded role in biodiversity–ecosystem functioning research. Despite high variability in published results, evenness–functioning relationships differ systematically by study type: the strongest evidence for positive relationships comes from studies directly manipulating evenness. When evenness varies naturally or as a consequence of other manipulations, outcomes differ by organism: mixed evenness–functioning relationships in plants, negative ones in phytoplankton and animals, and positive ones in bacteria. We synthesize a conceptual framework explaining how these relationships arise from species interactions. First, greater variation in species abundance (i.e., unevenness) may reflect trait variation with no effect on competitive ability, thus having no effect on total functioning (our *neutral variation hypothesis*). Second, unevenness reflects whether competition allows productive species to dominate, increasing functioning (i.e., the *fitness–function* relationship, generalizing the literature’s *mass-ratio hypothesis*). Finally, unevenness indicates the degree to which unbalanced competitive impacts drive some species to rarity (i.e., the balance between modern coexistence theory’s niche and fitness differences), decreasing ecosystem functioning (i.e., *differential competitive impacts*, analogous to the *complementarity hypothesis*). As we illustrate using simulations and experimental data, untangling these components provides mechanistic insight into varying evenness–functioning relationships.

---

Biodiversity matters for ecosystem functioning. A wealth of evidence shows that communities with more species tend to have higher levels of crucial ecosystem functions such as productivity and nutrient cycling (Cardinale *et al*. 2012). In the face of unprecedented changes in biodiversity patterns (Dornelas *et al*. 2014; Murphy & Romanuk 2014; Vellend *et al*. 2017), this suggests that ecosystem functioning may also be under threat (Cardinale *et al*. 2012; Hillebrand *et al*. 2008; MacDougall *et al*. 2013). Yet, our ability to understand real-world communities has not kept pace with the increasingly clear picture offered by decades of biodiversity experiments (Jiang *et al*. 2009). In contrast to positive experimental *biodiversity–ecosystem functioning* relationships reported across taxonomic groups and ecosystems (Cardinale *et al*. 2012; O’Connor *et al*. 2017), evidence from natural communities has revealed relationships which vary greatly in direction and strength (van der Plas 2019). Accordingly, a key challenge in biodiversity–ecosystem functioning research is explaining how and why real communities depart from traditional biodiversity experiments’ assumptions (Allan *et al*. 2025; Hagan *et al*. 2021).

An emerging perspective highlights that biodiversity–ecosystem functioning research has often overlooked the role of *community structure* (Hillebrand *et al*. 2008). Most studies have focused on *species richness*—the number of species in a community—rather than metrics that also capture their abundances (Roswell *et al*. 2023). However, beyond richness, biodiversity also depends on how similar species are in abundance, i.e., their *evenness* (Margalef 1958; Pielou 1966). Variation in species’ abundance (i.e., *unevenness*) is a universal feature of ecological communities (Avolio *et al*. 2019; McGill *et al*. 2007), suggesting that the highly even communities assembled in most biodiversity experiments neither represent natural communities (Jiang *et al*. 2009) nor reproduce realistic patterns of biodiversity loss (Zavaleta & Hulvey 2004). Indeed, community structure, not species richness, may be the biodiversity component most significantly affected by human disturbance (Blowes *et al*. 2022), as shown by well-documented declines in the abundance of dominant species worldwide (van Klink *et al*. 2024).

Ever since early studies introduced evenness as a predictor of ecosystem functioning (Nijs & Roy 2000; Wilsey & Potvin 2000), a small but growing literature has emphasized that evenness is an integral part of biodiversity with important consequences for functioning (Hillebrand *et al*. 2008). In many cases, evenness may affect ecosystem functioning even more strongly than richness (Filstrup *et al*. 2019; Mancuso *et al*. 2023; Zheng *et al*. 2023). Interactively, evenness may also change the direction of the relationship between richness and ecosystem functioning (Hordijk *et al*. 2023; Maestre *et al*. 2012). Yet the field remains rife with challenges. Empirically, *evenness–functioning relationships* have varied widely between studies (even in similar grassland systems: e.g., Wilsey & Polley 2004; Wilsey & Potvin 2000) or even among the treatments and time points of a single study (e.g., Shovon *et al*. 2022). The interpretation of evenness also remains controversial: theoretical models have disagreed on plausible mechanisms through which evenness should affect functioning (Nijs & Roy 2000; Norberg *et al*. 2001; Rohr *et al*. 2016), statisticians have differed on which *evenness index* best measures it (Chao & Ricotta 2019; Roswell *et al*. 2023; Tuomisto 2012), and recent debate has even questioned the validity of the concept itself (Alroy 2025).

We integrate published evidence with new theory to explain how and when evenness relates to ecosystem functioning (see Box 1 for key terms). We begin by quantitatively analyzing evidence from previously published *evenness manipulation experiments* as well as observational studies of natural communities (section “Empirical evidence: do evenness–functioning relationships vary systematically?”). Though reported evenness–functioning relationships are highly variable, we identify clear trends suggesting the drivers of these relationships differ fundamentally between systems. Thus, we synthesize a conceptual framework to reconcile this variability (section “Framework: the three drivers of (un)evenness”). Drawing upon recent developments in coexistence theory (Wan *et al*. 2025) and simulations of a resource competition model, we find that unevenness reflects three distinct ways in which species interactions generate variation in abundance (summarized in Fig. 1), each with different functional consequences: (1) **neutral variation** in species’ productivity (or another function), which has no effect on total functioning; (2) a **fitness–function relationship** in which more competitive species are also more productive, creating a negative evenness–functioning relationship; and (3) **differential competitive impacts** on species, which promote a positive relationship between evenness and functioning. Demonstrating this framework, we use empirical data from a grassland biodiversity experiment to show how assessing the drivers of unevenness can explain the direction of evenness–functioning relationships. Finally (in section “Future perspectives: integrating community structure into biodiversity science”), we highlight how future studies can combine more thoughtfully designed experiments with theoretical advances to gain a more mechanistic picture of what drives evenness and how this in turn affects ecosystem functioning. In doing so, biodiversity–ecosystem functioning research can build a more nuanced understanding of how the entire structure of communities, not just their species richness, shapes ecosystem functioning in the real world.

**Figure 1.**
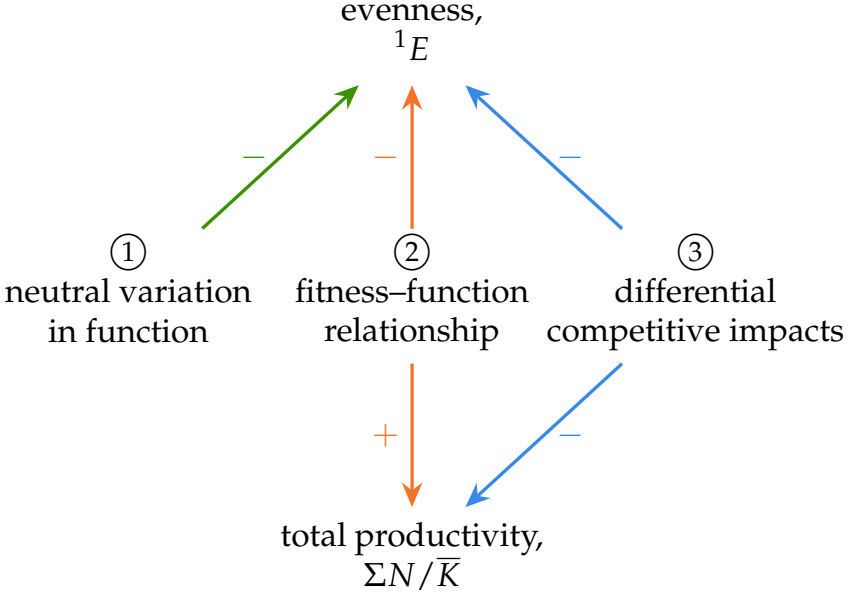
Framework: three drivers of unevenness. We identify three processes decreasing evenness ^1^*E*, each with distinct impacts on ecosystem functioning 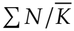. *Process 1: neutral variation* (green) in species’ productivity (or other function of interest) has no effect on total community functioning because it is unrelated to competitive ability. *Process 2: fitness–function relationships* (orange), wherein more competitive species are also more productive, increase the community’s total functioning. Because evenness and functioning are oppositely impacted, the overall evenness–functioning relationship is negative. *Process 3: differential competitive impacts* (blue) cause variation in abundance while reducing total functioning, reflecting decreased niche differentiation. Since evenness and functioning are affected in the same direction, the evenness–functioning relationship is positive.

## Box 1.

*Glossary*

In this Glossary, we define key terminology and related concepts in order of their appearance in the main text (italicized).

- *Community structure*: the composition and relative abundance of species in an ecological community, as opposed to *species richness*, which is simply the total number of species.
- *Evenness*: a property of community structure reflecting how similar species are in their abundances (Pielou 1966). Its converse, *unevenness*, measures variation in species abundances (Chao & Ricotta 2019): an uneven community is dominated by relatively few highly abundant species. Together, evenness and richness make up the two components of *diversity* (Lloyd & Ghelardi 1964; Pielou 1966): conceptually,

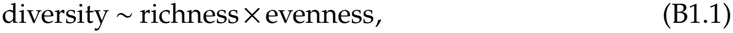

though precise mathematical details vary (Chao & Ricotta 2019).
- *Evenness–functioning relationship*: a component of overall *biodiversity–functioning* relationships: do communities with higher evenness also have different levels of *ecosystem functioning*? We consider functioning broadly, encompassing traditionally studied functions such as biomass, productivity, or nutrient cycling, as well as other services (Ehrlich & Ehrlich 1981) like pollination.
- *Evenness metric*: any of several quantitative measures of evenness calculated from species abundances. We follow the notation of Tuomisto (2012) for these different metrics (Appendix S1). Our main quantitative analyses use ^1^*E* (Sheldon 1969), often termed *Hill’s evenness* (Hill 1973),

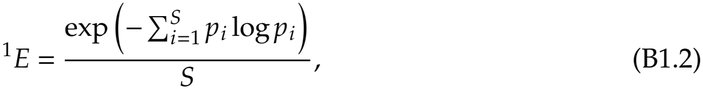

where the denominator *S* is simply species richness, and *p*_*i*_ represents the relative abundance of species *i*, such that the numerator is the exponential of Shannon diversity. We compare this to alternative evenness metrics in our supplemental analyses (Appendices S1–S4).
- *Evenness manipulation experiment*: an approach extending the design of typical richness-focused *biodiversity manipulation experiments* to also encompass evenness. These may be *direct*, in which species abundances are manipulated, or *indirect*, in which they respond to some other manipulation such as resource availability or species composition.
- *Complementarity hypothesis*: the hypothesis that mixed communities exhibit higher ecosystem functioning because of interactions among species, such as resource partitioning, facilitation, and other biotic feedbacks (Barry *et al*. 2019; Loreau & Hector 2001).
- *Mass-ratio hypothesis*: a hypothesis that proposes that the traits and identity of the most dominant species determine the rate of ecosystem functions (Grime 1998).
- *Modern coexistence theory*: a theoretical framework (Chesson 2000) summarizing the processes allowing species to coexist into two quantitative metrics: species coexist when *niche difference*, measuring the *stabilizing* effect of processes such as resource partitioning or facilitation, is greater than *fitness difference*, measuring the competitive hierarchy between species (Adler *et al*. 2007). In our analyses, we define niche and fitness difference as

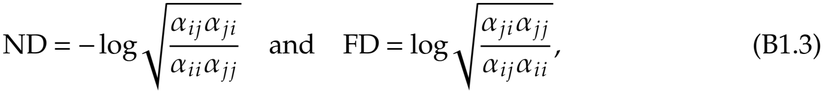

respectively, where *α*_*ij*_ is the per capita effect of species *j* on species *i*. As in Johnson *et al*. (2022), we define these logarithmically—i.e., ND = −log*ρ* and FD = log *f*_*i*_/ *f*_*j*_ in terms of the more familiar niche overlap and fitness ratio metrics (Chesson 2000; Letten *et al*. 2017)—such that coexistence requires ND > |FD| (Wan *et al*. 2025). *Functional coexistence theory* (Wan *et al*. 2025) extends this framework to show that niche and fitness, combined with species’ intrinsic levels of a *function* of interest, can predict the overall structure and functioning of communities.

## 1. Empirical evidence: do evenness–functioning relationships vary systematically?

To motivate our synthesis, we begin by surveying the growing literature on evenness as a predictor of ecosystem functioning. We assembled the largest compilation to date of experimental and observational studies reporting evenness–functioning relationships (Box 2, 118 studies). In line with previous work examining a subset of this literature from conceptual (Hillebrand *et al*. 2008, *∼*18 studies) or quantitative perspectives (Rohr *et al*. 2016, 26 studies; Lewandowska *et al*. 2016, *∼*15 studies), we find that the direction of evenness–functioning relationships varies widely across studies (Fig. 2). However, our statistical analysis of qualitative study outcomes also found clear trends explaining some of this variability: study type (Fig. 2a) and organism (Fig. 2b) significantly affected reported evenness–functioning relationships.

**Figure 2.**
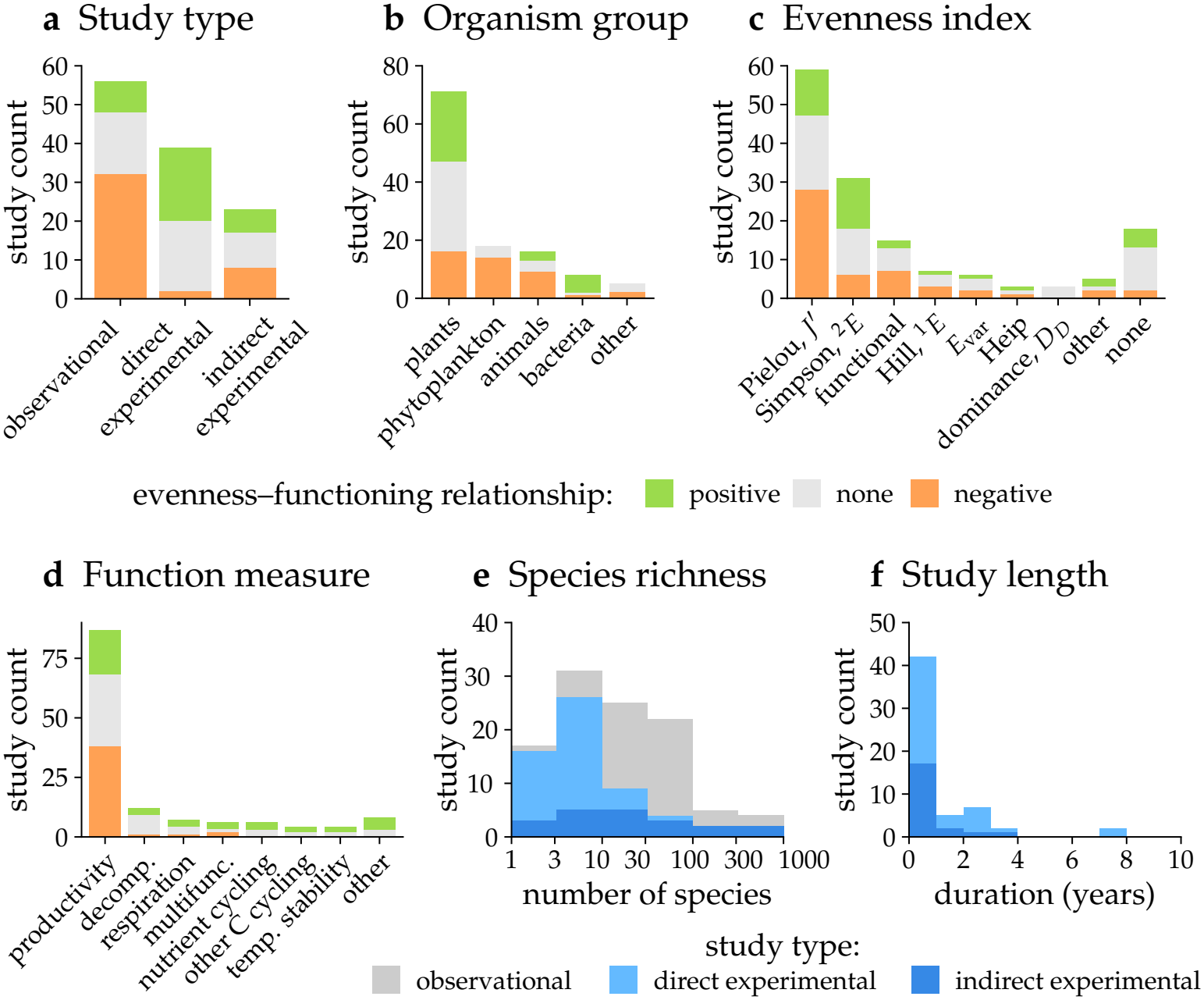
Variation in evenness–functioning studies. System, methodology, and outcomes vary across 118 studies relating evenness and ecosystem functioning (see Box 2 for methods and statistical results). Bar plots indicate study outcomes for *(a) study type* (see Box 2 for definitions), *(b) organism group, (c) evenness metric* (notation follows Tuomisto 2012; see Appendix S1 for definitions), and *(d) function measure*. Histograms show how the *(e) number of species* (note logarithmic *x*-axis) and *(f) study length* vary by study type. Observational studies are omitted from panel (f) because their duration does not reflect the timescale of evenness responses. Abbreviations: decomp., decomposition; multifunc., multifunctionality; other C cycling, other carbon cycling; temp. stability, temporal stability.

### Box 2.

*Case study: reviewing and analyzing evidence from the literature*

We searched Google Scholar for articles mentioning “evenness” or “dominance” in combination with “ecosystem functioning”, “biomass”, and “productivity”. We retained only studies testing or discussing the relationship between evenness and functioning, and added studies from previous syntheses (Hillebrand *et al*. 2008; Rohr *et al*. 2016) or manual searches for subsets of these keywords. In this Box and Figure 2, we analyze 118 studies which reported empirical findings from observational studies or biodiversity manipulation experiments. We coded evenness–functioning relationships as positive, negative, neutral (e.g., no significant relationship), or variable (e.g., dependent on treatment or species composition). Since most studies lacked effect sizes or raw data, formal meta-analysis was impossible. Instead, we used logistic regression to test how study characteristics influenced outcome, running separate models for positive and negative findings and evaluating significance with likelihood ratio tests (details in Appendix S2).

*Study type*.*—*Out of all study characteristics, study type had the strongest effect on outcome. Studies generated evenness differences in three ways. Nearly half (47%) were observational, relating naturally occurring variation in evenness and functioning. The remaining studies involved experimental manipulation: some directly manipulated evenness by maintaining prescribed species proportions (direct experimental: 33%), while others manipulated species composition in order to take advantage of indirect evenness changes (indirect experimental: 19%). Study type significantly affected the probability of both positive (*p* = 0.001) and negative (*p* < 0.001) evenness–functioning relationships. Specifically, studies directly manipulating evenness reported positive relationships in 49% of cases (95% confidence interval: 33–64%), significantly more than other study types, and negative relationships in only 5% of cases (95% confidence interval: 1–15%), significantly less than other study types.

*Organism group*.*—*Organism group also determined study outcome. The vast majority of studies have focused on terrestrial plants (60%), with fewer studying phytoplankton (15%) and animal (14%) communities; other groups remain understudied (other: one study each from lichens and fungi, and three from macroalgae). Organism group significantly affected the probability of observing negative (*p* < 0.001) and positive (*p* < 0.001) evenness–functioning relationships, even controlling for study type (*p* < 0.001 and *p* = 0.001, respectively). For instance, plant studies reported negative relationships in only 23% of cases (95% confidence interval: 14–33%), significantly less frequently than phytoplankton (unadjusted pairwise *p* < 0.001) or animal studies (*p* = 0.010). Bacterial studies frequently reported positive relationships (75% of cases, 95% confidence interval: 41–95%), significantly more frequently than plant (*p* = 0.038) or animal studies (*p* = 0.013).

*Evenness index*.*—*Studies applied diverse ways to quantify evenness, though we did not find evidence that these resulted in systematic differences in outcome. We identified 15 evenness metrics (Appendix S1), 5 of which were only applied once or twice (Fig. 2c; other). Nonetheless, the majority of studies have concentrated on a few widely applied evenness indices, most commonly Pielou (1966)’s *J*^′^ (50%) or measures based on Simpson’s diversity index (26%) such as ^2^*E* (notation due to Tuomisto 2012). Fig. 2c groups 4 different Simpson-based metrics together because many studies did not specify which variant they used. More recently, several trait-based studies have quantified Villéger *et al*. (2008)’s functional evenness (13%), whereas recent studies have increasingly used Hill (1973)’s evenness quotient ^1^*E* (6%). We found no significant effect of evenness index on the probability of a positive (*p* = 0.121) or negative conclusion (*p* = 0.120), even accounting for study type (*p* = 0.408 and *p* = 0.332, respectively).

*Other study characteristics*.*—*Studies measured 18 distinct functional outcomes, but the majority (74% of studies; Fig. 2d) focused on some measure of biomass or productivity (visualized and analyzed together here, but see Appendix S2). Neither positive (*p* = 0.467) nor negative (*p* = 0.069) outcomes differed significantly by function measure after accounting for study type. Experiments used relatively small communities (median: 4 species for direct, 17 for indirect; Fig. 2e), whereas observational studies investigated more diverse communities (median: 33 species); communities rarely exceeded 100 species (10% of studies). We also recorded study length, defined as the time from experimental manipulation to final measurements of evenness and functioning (Fig. 2f); this excludes observational studies, whose duration does not reflect the timescale of functional responses. Direct and indirect experiments were generally short: most studies lasted one year or less (69%; median: 142 days), and only 5 studies lasted at least five years. Correcting for study type, we found that outcome was significantly affected by neither species richness (*p* = 0.587 for positive outcomes, *p* = 0.854 for negative) nor study duration (*p* = 0.440 and *p* = 0.459, respectively).

### 1.1 Evenness–functioning relationships are more positive under direct evenness manipulation

Some of the strongest and most consistent evidence that evenness affects ecosystem functioning comes from experiments which directly manipulate evenness by varying initial relative abundance within one or more fixed sets of species (the *direct experimental* approach; 39 studies). In line with this evidence, we found that direct experiments almost never noted negative relationships between evenness and functioning, in significant contrast to other study types (Fig. 2a, Box 2); similarly, they also more frequently found positive relationships. Wilsey & Potvin (2000) found that grassland communities with higher evenness had higher total and belowground biomass after one growing season, regardless of species composition or the identity of the dominant species. Subsequent work, mostly in grassland systems (but see Collet *et al*. 2014, in trees), has largely supported this trend. In a large cross-site experiment, Kirwan *et al*. (2007) found a significant positive effect of evenness on biomass at nearly all locations. Experimentally increasing plant community evenness also seems to increase decomposition (Fan *et al*. 2024; Orwin *et al*. 2014), microbe-mediated nitrogen cycling (Lamb *et al*. 2011), and water retention (Orwin *et al*. 2014), and may increase nutrient stocks by preventing losses to leaching (Orwin *et al*. 2014) or denitrification (Ribas *et al*. 2015). Indeed, of the several studies reporting no overall evenness–functioning trend (e.g., Mischkolz *et al*. 2016), many nonetheless found indirect evidence for a positive effect of evenness, highlighting, for instance, enhanced complementarity in even communities (Wilsey & Polley 2004), the role of evenness changes within specific guilds (Huang *et al*. 2013; Isbell *et al*. 2008), or indirect consequences of evenness via local extinction (Polley *et al*. 2003). Thus, we conclude that directly increasing evenness in plant (or at least grassland) systems generally promotes ecosystem functioning. However, evidence from other systems is too limited to infer whether this trend generalizes. On the one hand, positive relationships also held in two animal experiments (Crowder *et al*. 2010; Mei *et al*. 2024) and a single bacterial study (Wittebolle *et al*. 2009). On the other hand, Lemieux & Cusson (2014) found no relationship in macroalgae, whereas Maestre *et al*. (2012) reported a negative relationship in a lichen microcosm—one of only two direct experiments to report this outcome. Thus, we highlight the need for direct evenness experiments in a wider range of systems.

### 1.2 Evenness–functioning relationships differ by organism

We found strong evidence that evenness–functioning relationships systematically vary according to organism (Fig. 2b, Box 2), just as the effect of richness varies between taxonomic groups (O’Connor *et al*. 2017). Given the challenge of directly manipulating non-plant systems, this comparison mainly involved evidence from our other two study types: *indirect experimental* studies where evenness varied indirectly as a result of manipulating species composition, resources, or other factors (23 studies) and *observational studies* where evenness reflected some existing environmental gradient (56 studies). While some groups remained too understudied to draw general conclusions (Fig. 2b: “other”), we detected significant differences when comparing plant communities to animal, phytoplankton, and bacterial communities (Box 2). This contrasts with a previous meta-analysis in which Lewandowska *et al*. (2016) showed negative effects of evenness across systems—likely reflecting our greatly expanded dataset, which included bacterial studies and a wider range of evidence from plants. Taken together, we posit that these systematic differences in evenness–functioning relationships may reflect the different ways in which competition is structured in plant and non-plant systems.

#### Variable evenness–functioning relationships in plants

In plants, observational and indirect experimental work shows high variability in evenness–functioning relationships. In the first study to propose investigating this relationship, Drobner *et al*. (1998) demonstrated that evenness and biomass were negatively correlated across a plant productivity gradient. Yet subsequent work, mainly observational studies and indirect experiments, has reported a wide range of outcomes (Fig. 2b, Appendix S2), borne out even in studies and syntheses at the largest scales. Across a global grassland experiment (NutNet, *∼*40 sites: Adler *et al*. 2011), more even communities tended to be less productive, but this relationship was weak and highly variable across sites (Lewandowska *et al*. 2016), its influence relatively minor compared to other drivers (Fay *et al*. 2025). Similarly, global studies in forest systems (Hordijk *et al*. 2023; Ondei *et al*. 2023) have found no consistent relationship between tree community evenness and productivity, in line with the varying results of regional (e.g., Padilla-Martínez *et al*. 2024; Torresan *et al*. 2020) and local-scale forest studies (reviewed in Zhang *et al*. 2012). Hordijk *et al*. (2023) showed that this variability could largely be attributed to biome and species richness, with more negative evenness–productivity relationships in higher-latitude and species-poor forests. Nonetheless, it remains unclear which underlying biological mechanisms drive macroecological patterns in plant evenness–functioning relationships.

#### Negative relationships in phytoplankton

Outside of plant systems, we found more consistent trends: for instance, evenness–functioning relationships were almost always negative in phytoplankton (Fig. 2b; 18 studies). Experiments (Declerck *et al*. 2007; Gamfeldt & Hillebrand 2011) have supported a negative association between evenness and standing biomass, though Hillebrand & Lehmpfuhl (2011) found the direction depended on scale and resource imbalance. Observational approaches have also tended to show negative correlations between evenness and biomass (see meta-analysis of Lewandowska *et al*. 2012), including several regional or continental-scale surveys (Filstrup *et al*. 2014, 2019; Lehtinen *et al*. 2017). In contrast to the finding that all primary producers tend to show positive richness effects on productivity (O’Connor *et al*. 2017), the differences we found between plants and phytoplankton suggest that evenness may index a different set of competitive processes driving ecosystem functioning.

#### Negative relationships in animals

Similarly, we found that animal communities (16 studies) with higher evenness tend to have lower levels of functions such as total biomass. Observational work from aquatic systems has shown this relationship for fish (Eger *et al*. 2021; Maureaud *et al*. 2019; Wang *et al*. 2024) and their metazoan parasites (Mouillot *et al*. 2005), zooplankton (St-Gelais *et al*. 2023; but see Filstrup *et al*. 2014), and aquatic benthic invertebrates (Clare *et al*. 2022; Dangles & Malmqvist 2004). Terrestrially, negative relationships also hold in large-scale studies of termites (Wijas *et al*. 2022) and bats (Estrada-Villegas *et al*. 2022). Moreover, a large body of work on ecosystem services in agriculture has found that animal evenness tends to be negatively associated with both pollination and pest control (see meta-analysis of Dainese *et al*. 2019). Despite this wealth of observational studies, animal communities have seldom been studied experimentally. Indeed, the few direct animal experiments in our analysis included two studies reporting anomalous positive evenness–functioning relationships: an early field-enclosure study of arthropod predators (Crowder *et al*. 2010) and a recent study on arthropods (Mei *et al*. 2024). These findings highlight the need for more experimental work on the drivers of evenness in animal systems.

#### Predominantly positive relationships in bacteria

Since the last efforts to synthesize the consequences of evenness (Hillebrand *et al*. 2008; Lewandowska *et al*. 2016; Rohr *et al*. 2016), work on microbial systems has rapidly taken up evenness as a predictor of functioning. We found strong evidence for positive evenness–functioning relationships in bacterial communities (8 studies). A foundational series of microcosm experiments demonstrating the importance of bacterial diversity for biogeochemical cycling manipulated the evenness of soil communities, either directly by varying initial abundance (Wittebolle *et al*. 2009) or indirectly through dilution (which decreases richness; Philippot *et al*. 2013). In both cases, more even communities had higher rates of nitrogen cycling (denitrification). Later experiments have shown positive relationships between evenness and additional functions such as productivity (García *et al*. 2022), bacterial respiration (Maron *et al*. 2018), or resistance to heat stress (Tardy *et al*. 2014; but see Shinfuku *et al*. 2024). Observational approaches have also found positive relationships between the evenness of real bacterial communities and functions such as nutrient uptake (Haig *et al*. 2015). Nonetheless, given the youth of this field, a few studies showing neutral (Shinfuku *et al*. 2024) or negative (Zhang *et al*. 2021) outcomes point to the need to further characterize the role of evenness in diverse microbial systems.

### 1.3. Other sources of variation: how consistent and realistic are current studies?

#### Evenness indices

An ever-growing list of evenness indices is available in the ecological literature. Out of twenty or more indices reviewed in recent literature (Chao & Ricotta 2019; Tuomisto 2012), a majority (i.e., 15 indices) have been applied at least once to study ecosystem functioning (Appendix S1). We were unable to detect any significant effect of evenness index on the direction of evenness–functioning relationships (Fig. 2c, Box 2). This might indicate that, in many cases, different indices measure similar underlying community properties. Nonetheless, since indices differ in their emphasis on dominant species (Hill 1973; Tuomisto 2012) and in how their values depend on species richness (Chao & Ricotta 2019; Kvålseth 2015), we stress the pressing need for consistency. As a step in this direction, newer studies have increasingly used the metric ^1^*E* (Sheldon 1969; often termed *Hill’s evenness* after Hill 1973, who defined it as part of a broader family of indices); indeed, Chisholm (2026) recently recommended this index for its intuitive theoretical interpretation. Consistent comparison of results will require recalculating evenness across old and new studies, or at least better understanding the theoretical relationship between different indices.

#### Functional outcome

Expanding beyond early work focusing on productivity, research on evenness–functioning relationships now encompasses a range of ecosystem functions and services—we identified 18 measures of functional outcomes across the studies in our analysis (Appendix S2). Nonetheless, the overwhelming majority of evidence remains focused on biomass or productivity (Fig. 2d, where the “productivity” category aggregates 4 related outcomes), and nearly half of the functional outcomes we identified (8 measures) were only reported in one or two studies (Fig. 2d, “other”). Though we did not detect a significant effect of function measure on experimental results, this may reflect the dearth of evidence for functions beyond productivity.

#### Species richness and time

Most studies have focused on relatively small communities (about 30 species or fewer), particularly experiments (most often fewer than 10; Fig. 2e). Meanwhile, experimental studies have usually measured responses within one or two years following direct or indirect evenness manipulation (Fig. 2f). Though we did not detect a significant effect of either species richness or study duration on evenness–functioning relationships, this may reflect limited data for outcomes at high richness and long time scales. Thus, it remains unclear how relevant reported evenness–functioning relationships are for natural communities, which may be highly diverse (ter Steege *et al*. 2019) and reflect the outcome of assembly and succession over incredibly long time scales (Wardle *et al*. 2008). Indeed, most commonly applied evenness indices are statistically dependent on species richness (Chao *et al*. 2012; Chao & Ricotta 2019), and studies at multiple scales (e.g., Cardinale & Palmer 2002; Hordijk *et al*. 2023) have shown that evenness and richness can have interactive effects on ecosystem functioning. Meanwhile, a small number of longer-term experiments and chronosequence observations (e.g., Finn *et al*. 2013; Schmitz *et al*. 2013; Shovon *et al*. 2022; Wardle *et al*. 2008) have demonstrated change over time in evenness–functioning relationships. Bridging the gap between experimental and natural communities will require a unified understanding of what drives richness and evenness, and what differentiates short- and long-term patterns of ecosystem functioning.

### 1.4. Existing explanations: why we need an integrated framework for evenness

Nearly two decades ago, Hillebrand *et al*. (2008) stressed a need to identify “what kind of processes influence the relationship between evenness and productivity.” This remains a pressing question today. Despite a growing number of hypotheses explaining the effects of evenness on ecosystem functioning, there is no consensus on when these different hypotheses may apply. Indeed, evenness–functioning research remains largely descriptive. Though 66% of studies in our analysis invoked specific mechanisms to explain the relationships they obtained (Appendix S2), only a handful actually compared hypotheses, e.g., through experimental manipulation or partitioning approaches. Here, we review the two major classes of explanations for evenness–functioning relationships, the *niche complementarity* and *mass-ratio* hypotheses.

*Niche complementarity hypothesis—Complementarity*, first applied to biodiversity–ecosystem functioning by Hooper (1998), posits that mixed communities exhibit higher function due to interactions between species such as resource partitioning, abiotic facilitation, and other biotic feedbacks (Barry *et al*. 2019). Building on classic work in plant ecology (e.g., Woodhead 1906) and crop yield research (see Trenbath 1974 for an early review), this perspective emphasizes that synergistic interactions can shape both community structure and function. Accordingly, if complementarity drives an ecosystem process, increased evenness should enhance this function (Hillebrand *et al*. 2008), as first proposed in early agricultural studies (e.g., de Wit 1960). Nonetheless, evenness–functioning studies have not always confirmed this expected positive relationship. Though Polley *et al*. (2003) were the first to specifically examine enhanced complementarity as a mechanism for positive evenness–productivity relationships, the direct experiment they performed to test this hypothesis failed to confirm their predictions. Similarly, Stevens & Carson (2001) explicitly rejected phenological complementarity (i.e., temporal niche partitioning) as an explanation for positive evenness–productivity relationships in an experiment indirectly manipulating evenness. On the other hand, Mattingly *et al*. (2007) indeed found higher productivity in more even communities due to more complementary resource use (i.e., lower light availability in even plots), while several further studies using direct evenness experiments (Collet *et al*. 2014; Nyfeler *et al*. 2009; Orwin *et al*. 2014; Polley *et al*. 2007; Schmitz *et al*. 2013) have attributed similar roles to complementarity. Beyond grassland experiments, the picture remains unclear. Though several observational studies have suggested complementarity as an explanation for positive correlations between evenness and functioning (e.g., in forests: Zhang *et al*. 2012; Zhou *et al*. 2026), few have directly tested this hypothesis.

#### Mass-ratio hypothesis

As first defined by Grime (1998), the *mass-ratio hypothesis* posits that functions such as productivity are “determined to an overwhelming extent by the traits and functional diversity of the dominant plants”. These dominance-driven processes constitute an important alternative hypothesis (Loreau 1998) for explaining biodiversity effects: ecosystem functioning depends not only on complementarity effects, but also on whether competition “selects” dominant species with systematically higher or lower contributions to functioning—later termed the *selection effect* (Loreau & Hector 2001). With this inherent emphasis on community structure, selection and the mass-ratio hypothesis have often been invoked to explain the role of evenness. However, it remains conceptually unclear what exactly they mean for evenness–functioning relationships. Polley *et al*. (2003) argued that selection should be relatively independent of evenness, as confirmed by the results of their experiment, yet several early theoretical (e.g., Norberg *et al*. 2001) and conceptual arguments (e.g., for early successional communities: Aarssen *et al*. 2003) anticipated negative effects of evenness, while the theoretical model of Nijs & Roy (2000) instead predicted higher productivity in even communities. Nonetheless, a number of empirical studies have pointed to the importance of dominant species for ecosystem functioning, including early work (Engelhardt & Ritchie 2001; Rusch & Oesterheld 1997) as well as more recent experiments (e.g., Sonkoly *et al*. 2019) and observational studies (e.g., Lee *et al*. 2022). Indeed, Lisner *et al*. (2023) found that removal of rare grassland species had little effect on productivity, leading them to posit mass-ratio effects, not complementarity, as main drivers of productivity in natural systems. Reconciling these findings with other studies highlighting positive, complementarity-driven evenness effects will require a broader understanding of how evenness–functioning relationships vary with ecological context.

## 2. Framework: the three drivers of (un)evenness

Focusing on cases where evenness reflects the effects of species interactions, rather than direct manipulation, we propose a general framework that reconciles the diverse expectations and findings of indirect and observational evenness–functioning studies. To do so, we draw upon the recently proposed *functional coexistence theory* (Wan *et al*. 2025), which synthesizes the processes driving species coexistence (the niche and fitness differences of *modern coexistence theory*) with their consequences for ecosystem functioning (the complementarity and selection effects of biodiversity–ecosystem functioning research). In doing so, we identify three kinds of processes that can drive variation in evenness, each with different implications for ecosystem functioning. We begin by introducing this framework (section “Theoretical framework”), relying on graphical and conceptual arguments summarizing the perspective of functional coexistence theory. In a pair of case studies, we demonstrate its ability to make quantitative predictions by applying it to a mechanistic competition model (section “Case study: quantitatively applying the framework”) and to data from a grassland biodiversity experiment (section “Case study: identifying drivers of evenness in empirical systems”).

### 2.1. Theoretical framework

#### Scope: indirect evenness–functioning relationships

We highlight the need to differentiate direct and indirect relationships between evenness and ecosystem functioning. The relatively consistent positive evenness–functioning relationships in direct experiments (Fig. 2a) are well explained by enhanced complementarity (Hordijk 2026; Mattingly *et al*. 2007). On the other hand, the variable relationships from indirect and observational approaches reflect a more complicated set of processes driving both evenness and functioning. Indeed, several studies (e.g., Finn *et al*. 2013; Hagan *et al*. 2021; Schmitz *et al*. 2013; Sonkoly *et al*. 2019; Stachová & Lepš 2010) have demonstrated the difference between direct and indirect evenness–functioning relationships by contrasting immediate responses to evenness manipulation (i.e., the direct experimental approach) with longer-term responses where community structure reflects the outcome of community interactions (i.e., indirect). Our framework focuses on the latter case, explaining how underlying competitive dynamics can create indirect and variable relationships between evenness and ecosystem functioning. This generalizes previous theoretical work (Appendix S2) positing that evenness patterns are mediated by mechanisms such as growth rate (Nijs & Roy 2000), body size (Pigot *et al*. 2025), trophic interactions (King & Pimm 1983; Thébault & Loreau 2003), or other competitive processes (Aarssen *et al*. 2003), unifying the varying functional outcomes predicted by these studies.

#### Functional coexistence theory

We propose that the different relationships observed between community evenness and ecosystem functioning in indirect and observational studies can be explained in terms of the competitive dynamics which also drive species coexistence and community structure. Specifically, we apply the functional coexistence theory framework recently proposed by Wan *et al*. (2025) to synthesize the drivers of coexistence (i.e., modern coexistence theory) and their effects on ecosystem functioning. Under functional coexistence theory, species abundance is determined by two species-level properties (Fig. 3a, left plot). *Function* is the ability of species to reach high abundance—corresponding to measures of functioning such as biomass or productivity—when growing alone. Meanwhile, *fitness* captures the ability of species to persist under competition with the rest of the community. Together, fitness and function determine both community structure and total ecosystem functioning: a species’ relative abundance and its contribution to total functioning are directly proportional to its fitness and function components (Fig. 3a, right plot). Accordingly, changes in evenness can be driven by three processes: changes in variation in function among species in the community (process 1, *neutral variation in abundance*; Fig. 3b), changes in how function and fitness covary across species (process 2, *fitness–function relationship*; Fig. 3c), or variation in species’ fitness caused by interspecific competition (process 3, *differential competitive impacts*; Fig. 3d). Because each of these processes has a different relationship to the total function of the community, they give rise to evenness–functioning relationships with different slopes.

**Figure 3.**
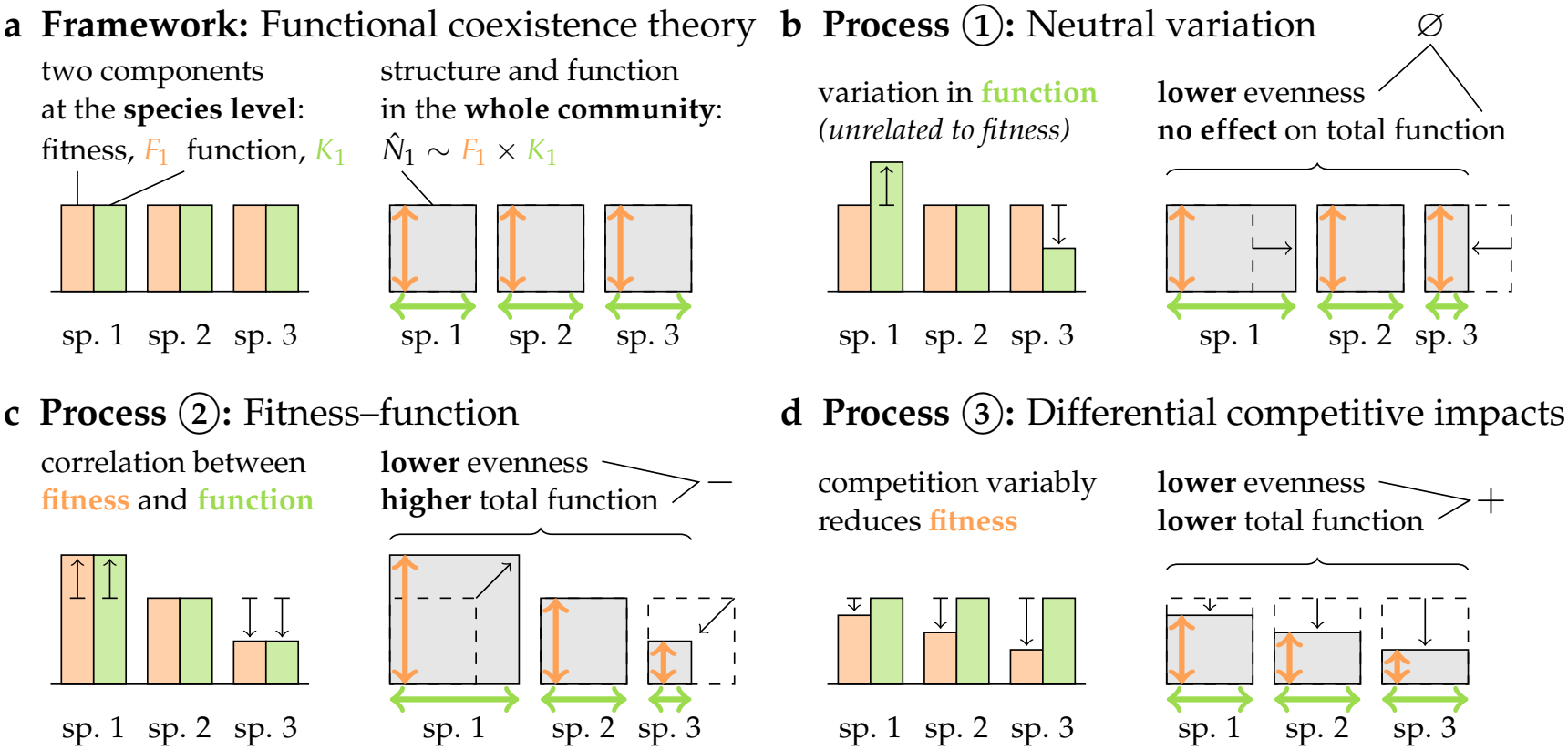
Applying functional coexistence theory to evenness and functioning. *(a) Framework:* Functional coexistence theory identifies two species-level components, fitness (performance under competition) and function (here, productivity), represented respectively by the height of orange and green bars (left plot). Together, these predict species abundance, indicated by the area of the gray boxes (right plot), thus determining evenness (relative size of boxes) and total productivity (total area of all boxes). In the remaining panels, we illustrate how varying the two components (left plots) affects community structure and productivity (right plots), yielding different evenness–functioning relationships (*∅*: no relationship; −: negative; +: positive). *(b) Process 1:* We vary function alone, finding lower evenness but no effect on total productivity (i.e., no evenness–functioning relationship). *(c) Process 2:* We vary fitness and function in a positively correlated way. This results in lower evenness but higher total productivity (i.e., a negative evenness–functioning relationship). *(d) Process 3:* We variably decrease fitness to represent the impact of niche overlap. This decreases both evenness and total productivity (i.e., a positive evenness–functioning relationship).

#### Process 1: neutral variation in abundance—no evenness–productivity relationship

First, when species vary in productivity while growing alone (function), but this is unrelated to competition (fitness), we predict no evenness–productivity relationship: changes in evenness reflect neutral variation in abundance with no effect on total productivity. We illustrate this process in Fig. 3b by varying species’ individual function (green bars) without changing the overall mean, resulting in a less even community (right plot: variation in area of gray boxes). Because this functional variation is uncorrelated with fitness (orange bars), total function remains unchanged (total area of gray boxes). Thus, echoing the perspective of functional coexistence theory, we point to the importance of considering intrinsic variation in species’ functional attributes (Wan *et al*. 2025): for instance, biomass production or the levels of other functions per unit biomass (see Ardichvili *et al*. 2026). While a few studies have modeled evenness in the absence of direct competition (e.g., Nijs & Roy 2000), our framework is the first to clarify that evenness need not be correlated with ecosystem functioning— which we term the *neutral variation hypothesis* for evenness–functioning relationships.

#### Process 2: fitness–function relationship— negative

Second, when evenness variation reflects the correlation between species’ function (e.g., productivity) and their competitive ability, we predict evenness will be negatively associated with productivity, an outcome closely related to the previously proposed mass-ratio and selection effects. In Fig. 3c, we illustrate a negative evenness–functioning relationship where the correlation between fitness and function has been increased (left plot), making the community more uneven (right plot: variation in area of gray boxes). However, because higher-functioning species are also competitively superior, the total functioning (total area of gray boxes) now increases, corresponding to a positive selection effect (*sensu* Loreau & Hector 2001). Conversely, introducing a negative fitness–function relationship would have increased evenness and decreased total functioning, also resulting in a negative evenness–functioning relationship. Our framework’s focus on fitness–function relationships accords with work from agricultural science (e.g., Montgomery 1912) and plant ecology (e.g., Clark *et al*. 2018) demonstrating pervasive tradeoffs between competitive ability and functional traits which may drive patterns of total functioning (Crawford *et al*. 2021). This generalizes the mass-ratio hypothesis (Grime 1998), emphasizing that ecosystem functioning depends not just on dominant species, but rather on the relationship between competition and function across the entire community. Indeed, empirical studies highlight that rare species collectively play an important role in productivity (e.g., Swacha *et al*. 2023) and other ecosystem functions (e.g., Soliveres *et al*. 2016). Meanwhile, under the additive partition of biodiversity effects (Loreau & Hector 2001), these correlations between fitness and function correspond to the selection effect, where the tendency of productive (or high-functioning) species to dominate promotes higher total productivity. Bridging these two perspectives, our framework predicts that negative evenness–functioning relationships should predominate in systems where (1) community structure and function reflect the outcome of underlying competitive dynamics and (2) there is a strong correlation (positive or negative) between species’ competitive ability and their contribution to ecosystem functioning.

#### Process 3: differential competitive impacts— positive

Third, when community structure reflects changes in the degree to which species are negatively impacted by competition (i.e., in fitness), we predict a positive relationship between evenness and productivity. Fig. 3d represents this process conceptually: in the absence of competition, species’ fitnesses are necessarily equal (left plot: starting point of arrows), but competition introduces variation as it reduces fitness (orange bars). This makes the community less even (right plot: variation in area of gray boxes) as total productivity decreases (total area). In terms of coexistence theory (Adler *et al*. 2007; Chesson 2000), community unevenness in this scenario reflects the fact that species are no longer stabilized against competitive hierarchy (e.g., by underlying niche differentiation), allowing competitive species to dominate. On the other hand, the loss of stabilization—and thus, of its positive effect on functioning (Carroll *et al*. 2012; Wan *et al*. 2025)—also decreases the total functioning of the community. As a result, varying this process (i.e., the differential impact of competition) drives positive evenness–functioning relationships. Thus, our third process is consistent with the complementarity effect (*sensu* Hooper 1998; Loreau & Hector 2001) often invoked in the biodiversity–ecosystem functioning literature. Adding to the growing synthesis showing that the drivers of species coexistence have important functional consequences (Carroll *et al*. 2012; Godoy *et al*. 2020; Wan *et al*. 2025), we suggest that evenness can indicate the underlying role of niche partitioning in maintaining both diversity and ecosystem functioning. In contrast to previous theoretical explanations for positive evenness–functioning relationships, our framework emphasizes that this effect may not always predominate over the two other drivers of evenness. Thus, we emphasize that understanding evenness–functioning relationships requires identifying system-specific mechanistic drivers of evenness—that is, whether variation in community structure reflects functional variation, fitness–function relationships, or differential competitive impacts.

### 2.2. Case study: quantitatively applying the framework

The three processes in our functional coexistence theory–based framework can also be applied quantitatively. We use a mechanistic resource competition model (Box 3; Fig. 4a) to confirm our theoretical expectations: neutral variation in function, the fitness–function relationship, and differential competitive impacts each drive unevenness in the community, but affect total productivity in different ways. Following Wan *et al*. (2025), our approach is to consider the niche and fitness differences of modern coexistence theory (Box 1: eq. B1.3) alongside species’ function, as measured by the level of ecosystem functioning (here, biomass) reached when a species grows alone, i.e., carrying capacity *K*_*i*_. Theoretical and empirical work (Godoy *et al*. 2020; Wan *et al*. 2025) has shown that pairwise niche and fitness measures (Box 1: eq. B1.3) can be applied heuristically to predict functional outcomes in multispecies communities. Implementing this approach, we vary pairwise function (carrying capacity) differences (process 1), the correlation between pairwise fitness and function differences (process 2), or pairwise niche differences (process 3) to test the functional consequences of each of the evenness drivers under our framework (Fig. 4b).

**Figure 4.**
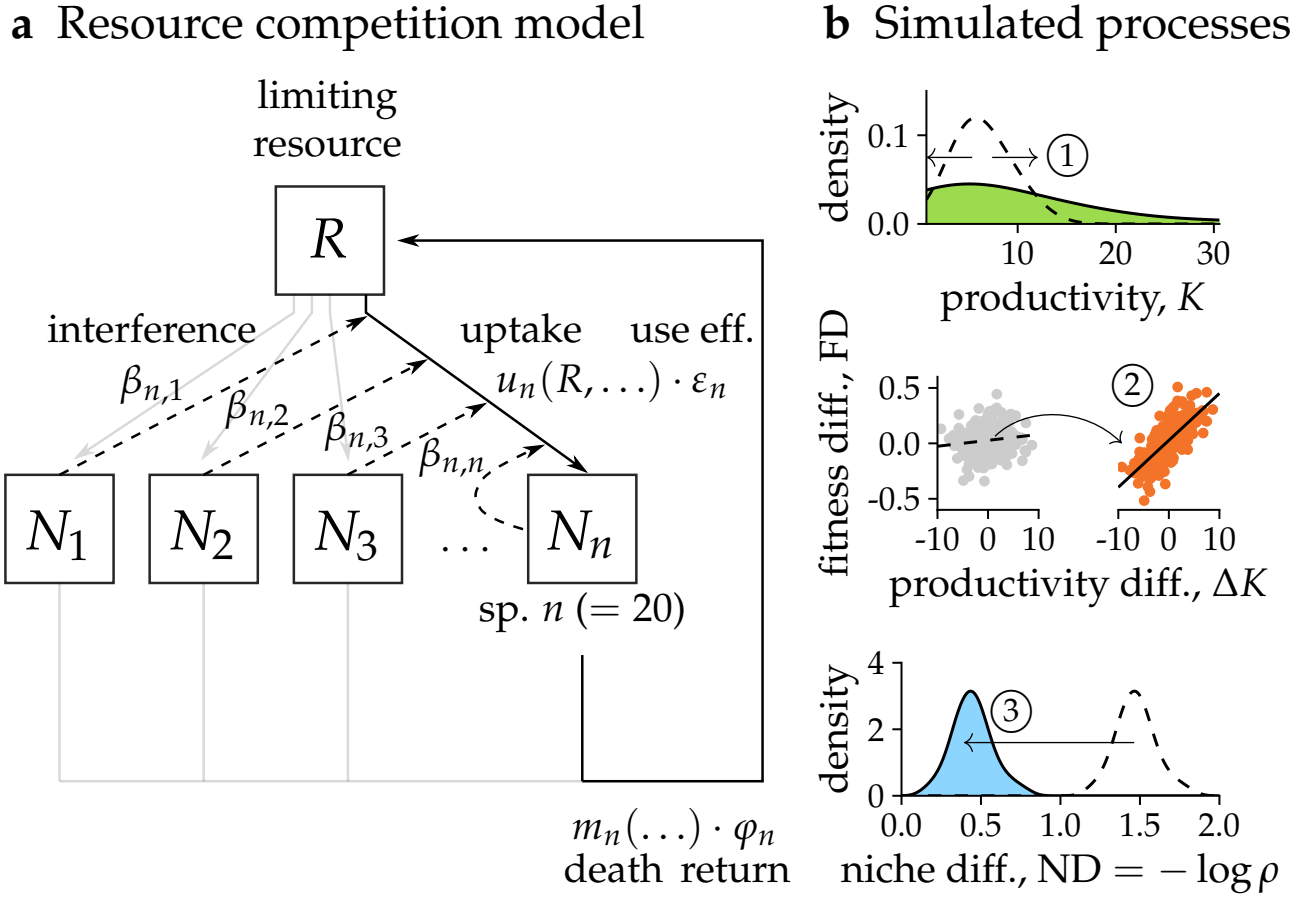
Simulation methods. *(a) Resource competition model*, as given in Box 3. We consider multiple (*n* = 20) species, *N*_1_, *N*_2_, …, *N*_*n*_ competing for a single limiting resource *R* with different uptake abilities *u*_*i*_ and resource use efficiencies *ε*_*i*_. Each species’ uptake ability is also reduced by indirect interactions (e.g., interference) according to the parameter *β*_*ij*_. *(b) Simulated processes*. We vary the *β*_*ij*_ values (detailed methods in Box 3) to vary productivity in isolation and pairwise niche and fitness metrics, according to processes 1–3 (Figs. 1 and 3). To test *Process 1* (neutral variation; top panel, in green), we increase variation of the species’ productivities in isolation (*K*_*i*_ ; *x*-axis). For *Process 2* (mass-ratio/fitness–function; middle panel, in orange), we increase the correlation and slope of the relationship between pairwise productivity difference Δ*K* = *K*_*i*_ − *K*_*j*_ and fitness difference FD = log *f*_*i*_ / *f*_*j*_. Finally, for *Process 3* (complementarity/stabilization; bottom panel, in blue) we decrease the pairwise niche difference (ND = −log*ρ*; *x*-axis) for all species pairs. Abbreviations: eff., efficiency; diff., difference.

#### Box 3.

*Case study: drivers of evenness in a mechanistic competition model*

Evenness and productivity are both consequences of species interactions within communities. Here, we apply a recent multispecies model of resource competition (Wan *et al*. 2025) to show how different community processes affect evenness and productivity.

*Model*.*—*The model (Fig. 4a) considers *n* species competing for a single limiting resource *R*, with abundances *N*_1_, *N*_2_, …, *N*_*n*_.

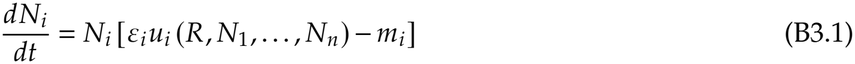

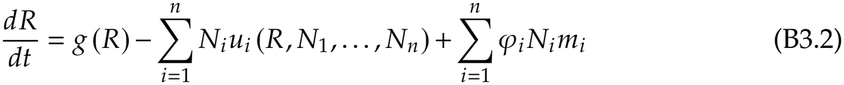

Resources are taken up by species according to an uptake function *u*_*i*_(*R, N*_1_, …, *N*_*n*_) and incorporated into biomass with efficiency *ε*_*i*_. After mortality, at rate *m*_*i*_, a fraction *φ*_*i*_ of the biomass is recycled back into the resource pool (assumed here to equal *ε*_*i*_^−1^, i.e., a closed resource cycle). Moreover, we assume that species also indirectly compete through interference or other non-resource-mediated interactions, letting uptake be

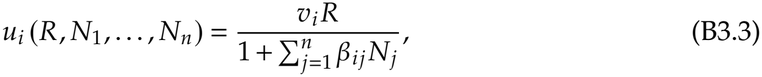

where *v*_*i*_ is maximum uptake and *β*_*ij*_ captures species *j*’s effect on species *i*’s uptake.

*Simulated processes*.*—*We generated a community of *n* = 20 species with random trait values (see Appendix S3) and adjusted the strength and structure of the interference interactions *β*_*ij*_ to obtain desired changes in species’ function (i.e., biomass when growing alone) *K*_*i*_, and in the distribution of the pairwise niche difference ND and fitness difference FD (calculated by evaluating eq. B1.3 according to effective competition coefficients *α*_*ij*_; see Appendix S3 and Wan *et al*. 2025). Our three simulations started from the same community with moderate correlation between pairwise function and fitness differences: corr(Δ*K*, FD) = 0.12 (Fig. 4b: dotted lines). For **process 1** (neutral variation in function; Fig. 4b), we increased among-species variation in productivity in isolation *K*. For **process 2** (fitness–function relationship; Fig. 4b), we manipulated the strength of the fitness–function relationship by introducing a more positive slope and correlation between pairwise productivity difference Δ*K* and fitness difference FD. Finally, for **process 3** (stabilization/complementarity; Fig. 4b), we reduced stabilizing niche differences by decreasing niche difference ND for all species pairs. We numerically simulated competition for a limiting resource (*R*_0_ = 100) until communities were near equilibrium (*t* = 10^6^ or longer). To investigate evenness–functioning relationships, we quantified community structure using Hill’s evenness ^1^*E* and measured community productivity as total equilibrium biomass scaled by average productivity, 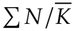 (Fig. 5). In a supplemental analysis, we also compare the relationship obtained using ^1^*E* to those obtained from 11 alternative evenness metrics (Appendix S3, Fig. S3.1).

**Figure 5.**
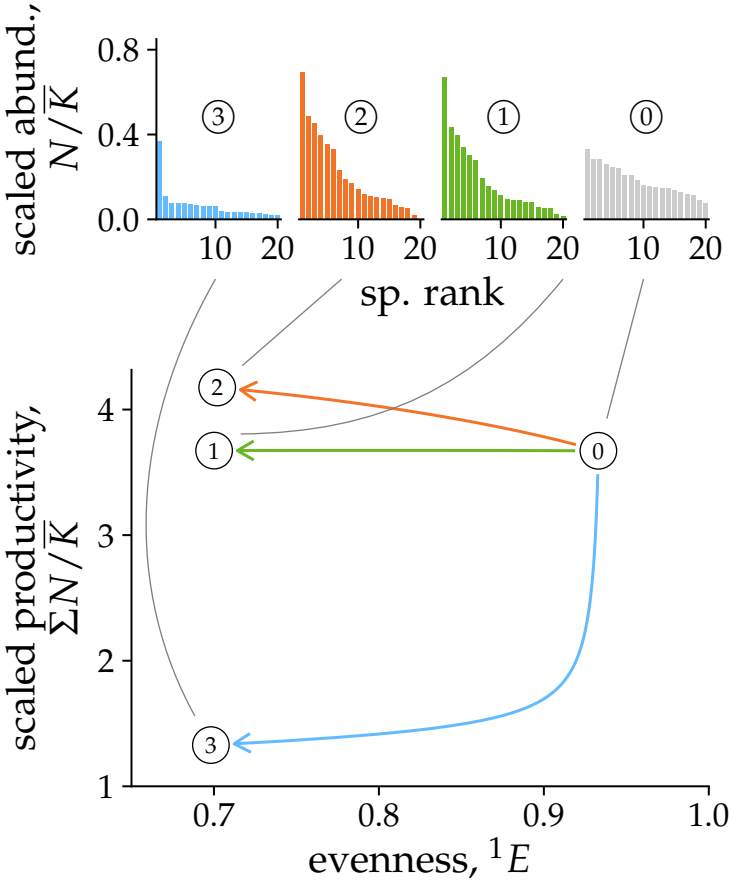
Simulation results. Starting from the same reference community (point 0), we simulate three scenarios corresponding to the hypotheses in the main text (points 1–3; colors corresponding to Fig. 4). We show the *community structure* (top panel) using rank–abundance curves: the *x*-axis gives the rank of a species by abundance, and the *y*-axis its abundance scaled by the average productivity 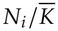. The bottom panel shows the *evenness–productivity relationship*. The *x*-axis gives the evenness ^1^*E* and the *y*-axis gives the total productivity of all 20 species, again normalized by average productivity: 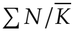. The processes differ in their impacts on productivity: under process 1 (neutral variation, green), productivity is unchanged; under process 2 (mass-ratio/fitness–function, orange), productivity increases as evenness decreases (negative relationship); and under process 3 (complementarity/stabilization, blue), both decrease (positive relationship).

#### Results

The three processes all decreased evenness (Fig. 5, top panels) relative to the starting community (point 0). However, they generated distinct evenness–productivity relationships (Fig. 5, bottom panel), matching our hypotheses. As expected, **process 1** (neutral variation) reduced evenness but had little effect on productivity, resulting in virtually no evenness–productivity relationship (slope: −0.01). In contrast, **process 2** (fitness–function) reduced evenness while increasing productivity, creating a negative relationship between the two outcomes (slope: −2.16), while **process 3** (differential competitive impacts) decreased both productivity and evenness, yielding a positive evenness–productivity relationship (slope: 10.74). Thus, we conclude that evenness–functioning relationships depend on which underlying competitive dynamics drive community structure and function. Indeed, the divergent outcomes we observed emerged under a single resource competition model (eq. B3.1), and moreover, were mediated by changes in a single mechanistic parameter (interference on resource uptake, *β*_*ij*_). This suggests that variation in evenness–functioning relationships may be ubiquitous across systems. Thus, mechanistic explanations of evenness’s relationship to ecosystem properties must account for multiple, contrasting drivers of evenness. By applying the metrics of functional coexistence theory to quantify changes in function, fitness, and their relationship, our framework can help untangle the different roles of these three processes in driving community structure and ecosystem functioning.

### 2.3. Case study: identifying drivers of evenness in empirical systems

Building upon our theoretical demonstration, our next case study illustrates how to link community structure to coexistence in real-world systems, allowing us to identify the drivers of ecosystem functioning. As described in Box 4, we take advantage of a long-term grassland biodiversity experiment (van Ruijven & Berendse 2009, indirect evenness manipulation) to parameterize a model of competition, allowing us to quantify the functional coexistence metrics of our framework (Fig. 6).

**Figure 6.**
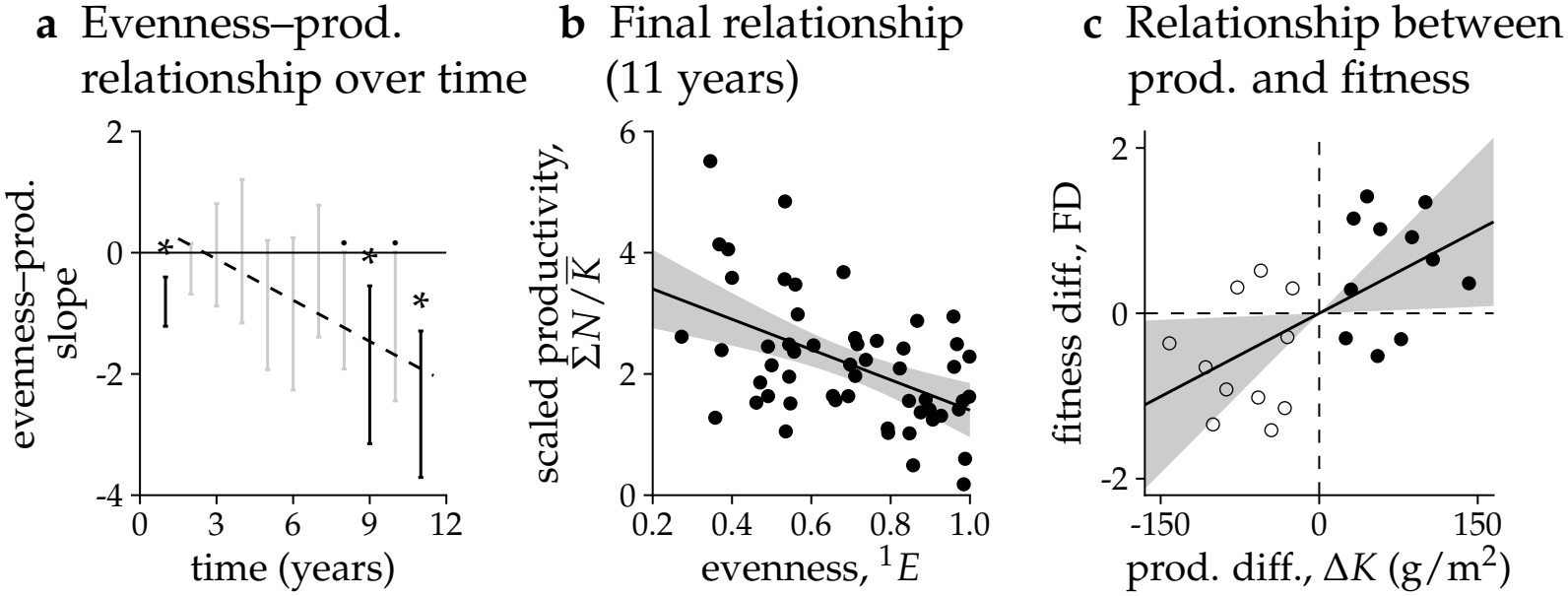
Evenness–productivity relationships in a biodiversity experiment. As a case study, we reanalyze 11 years of data from the experiment of van Ruijven & Berendse (2009). *(a) Evenness–productivity relationship over time*. We plot the slope (bars: 95% confidence interval) of the relationship between evenness and scaled productivity (as in panel b) for biomass harvested in each year of the experiment. Symbols indicate significant (asterisks: *p* < 0.05) or near-significant (dots: *p* < 0.1) relationships; the dashed line visually indicates the trend between years 2 and 11. *(b) Final relationship (11 years)* between evenness and productivity, corresponding to the last point in panel a, showing a significant negative relationship (*p* < 0.001; shading shows 95% confidence interval). *(c) Relationship between productivity and fitness*. For species pairs where the pairwise fitness difference FD = log *f*_*i*_ / *f*_*j*_ (*y*-axis) is defined, we plot its relationship with productivity difference (Δ*K* = *K*_*i*_ − *K*_*j*_, *x*-axis), which we found to be significantly positive (*p* = 0.036). We excluded pairs involving *Holcus lanatus*, which had no positive fitted monoculture equilibrium, leaving 11 species pairs. For visualization purposes, each species pair is shown twice, for each direction of the difference, but *p*-values and 95% confidence intervals (shading) reflect a linear regression for the positive Δ*K* direction of each pair only, with intercept constrained to zero. The majority of pairs fall in the upper right and lower left quadrants, indicating that more productive species in a pair tend to have higher fitness, and vice versa. Abbreviations: prod., productivity; diff., difference.

#### Box 4.

*Case study: evenness–productivity relationships in a long-term biodiversity experiment*

To explore how time and community interactions may influence evenness–productivity relationships in real-world systems, we reanalyzed data from an 11-year biodiversity manipulation experiment (van Ruijven & Berendse 2009). This provides a unique opportunity to test our framework: in contrast to most biodiversity experiments (e.g., all evenness studies depicted in Fig. 2), this experiment ran for over a decade, meaning final community structure (and thus, evenness) is likely to approximate the steady-state outcome of species interactions. *Experiment*.*—*In a temperate European grassland (Wageningen, the Netherlands), van Ruijven *et al*. (2003) assembled 102 experimental communities from a pool of 8 grass and non-legume forb species. Community composition was varied by randomly selecting 1, 2, 4, or 8 species from the species pool (with the constraint that no 2- or 4-species community was selected more than once), and maintained through monthly weeding of non-target species (van Ruijven & Berendse 2005). Variation in species richness and identity caused evenness to vary across communities (i.e., indirect manipulation). We used a time series of community composition data obtained by harvesting aboveground biomass at the end of the growing season, 1 to 11 years after establishment. Van Ruijven & Berendse (2009) reported results from the first eight years of the experiment, but did not include an analysis of evenness.

*Evenness–productivity relationships*.*—*For community composition data from each year, we calculated evenness using Hill’s evenness index (^1^*E*; Box 1). As a measure of productivity, we used total aboveground biomass from each plot standardized by the average biomass for the species in that plot, according to their average monoculture yields (following the theoretical examples in Box 3). We then regressed productivity against evenness for each year separately, excluding monocultures. We found that relationships between evenness and productivity changed over time (Fig. 6a). Evenness had a significant negative relationship with productivity in the first year of the experiment (black point with asterisk), but this did not persist in the immediately following years. However, the slope of the evenness–productivity relationship tended to become increasingly negative over time (dashed trend line), becoming significant (asterisk, *p* < 0.05) or nearly so (dot, *p* < 0.1) in the last 4 years of the experiment. Thus, by the end of the experiment (Fig. 6b), we found evidence for a significant negative evenness–productivity relationship (slope: −2.50; *p* < 0.001), supporting our assertion that evenness and productivity should be intimately linked in communities nearing steady state. We also compared yearly slopes and final-year relationships across twelve evenness metrics, finding generally consistent results (Appendix S4, Figs. S4.2 and S4.3).

*Identifying evenness–productivity drivers*.*—*We hypothesized that the negative evenness–productivity relationships should be driven by correlations between species’ fitness and function, i.e., productivity (Process 2; Fig. 3c). To test this hypothesis, we estimated species interactions in the system by fitting a Ricker model to the time series of species abundances (Appendix S4),

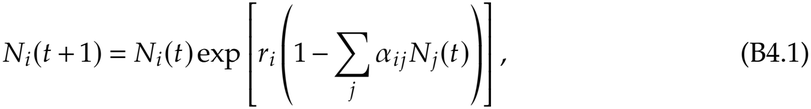

where *N*_*i*_(*t*) is the abundance of species *i* at time *t, r*_*i*_ is its intrinsic growth rate, and *α*_*ij*_ is the sensitivity of species *i* to competition from species *j*. This allowed us to calculate pairwise fitness differences (FD = log *f*_*i*_/ *f*_*j*_, eq. B1.3) and test whether they were related to pairwise productivity differences (Δ*K* = *K*_*i*_ − *K*_*j*_) between species (as in Fig. 4b, middle panel). Using pairwise productivity and fitness differences from species pairs where FD was defined, we found a significant positive relationship between fitness and productivity differences (Fig. 6c; *p* = 0.036), consistent with evenness changes being driven by fitness–productivity relationships. We excluded one species, *Holcus lanatus*, whose fit had no positive monoculture equilibrium—likely reflecting its inability to survive in later stages of the experiment (van Ruijven & Berendse 2005). Nonetheless, when we fitted this species using alternative means to ensure a positive monoculture equilibrium, the relationship between fitness and productivity differences remained significantly positive (Appendix S4, Fig. S4.1).

#### Time: a neglected driver of evenness–functioning relationships

We found that evenness–productivity relationships developed over time (Fig. 6a), emphasizing the importance of long-term studies relating community structure to ecosystem functioning. Our finding of dramatic changes in the role of evenness over the first years of the experiment parallels previous findings using this dataset: productivity was high at the beginning of the experiment but quickly declined (particularly in low-diversity plots; van Ruijven & Berendse 2009). However, the evenness–productivity relationships in our analysis showed a nonmonotonic trend: significantly negative at the beginning and end of the experiment, but not the middle (Fig. 6a). This mirrors biodiversity–productivity relationships in the same experiment, which increased in the first four years before stabilizing (van Ruijven & Berendse 2009), then increased again beyond eight years (J. van Ruijven, unpublished data). This suggests that the drivers of evenness–productivity relationships may shift over time as community structure develops. In emphasizing the importance of temporal dynamics, our findings accord with earlier work relating community structure to productivity. For instance, Norberg *et al*. (2001) used a theoretical model to highlight the difference between transient and long-term effects of community structure on productivity. Empirically, the foundational study of Mulder *et al*. (2004) found that dominance–productivity relationships intensified over the three years of a multi-site grassland experiment. In contrast to this early emphasis on time, most subsequent evenness–functioning studies have considered only a single time point (65% of studies; Appendix S2, Fig. S2.1). Nonetheless, observational evidence from chronosequences (Dou *et al*. 2023; Laird *et al*. 2003) and multi-year experiments (Nyfeler *et al*. 2009; Ribas *et al*. 2015; Shovon *et al*. 2022) support our finding that transient evenness–functioning relationships can differ from long-term outcomes. Thus, we emphasize the importance of measuring and modeling change in evenness–functioning relationships over realistic time scales of community development suited to the study system.

#### Relationship between fitness and productivity

We found evidence for a positive fitness–function correlation: a positive relationship in which species pairs with larger differences in fitness tended to have large differences in productivity (Fig. 6c, Box 4). Paralleling our framework’s predictions, this significant fitness–function relationship (process 2: Fig. 3) was associated with a negative evenness–productivity relationship (Fig. 6b). More uneven communities thus tend to contain species which differ in productivity, allowing competition to select for high-functioning species and increase total productivity. Indeed, van Ruijven & Berendse (2009) highlighted the importance of competitive differences for rapid initial changes in biomass: the highly productive grass *Holcus lanatus* dominated plots in the first year. Our findings indicate that relationships between competition and function can determine productivity even after the initial transient phase of community assembly. Indeed, as originally suggested by Laird *et al*. (2003), competitive tradeoffs may be a common driver of evenness–functioning relationships in natural systems, especially when considering longer time scales. A biodiversity experiment in forest trees (Shovon *et al*. 2022), for instance, found that fast-growing pioneer species dominated the early stages of community dynamics. Moving forward, we hope that quantitative approaches such as our functional coexistence framework, in tandem with long-term experiments, will allow researchers to specifically quantify these important relationships between fitness and function.

## 3. Future perspectives: integrating community structure into biodiversity science

In one of the first studies relating community structure to ecosystem functioning, Laird *et al*. (2003) contrasted the negative evenness–productivity relationships they observed across three old-field plant communities with the positive relationship reported in an earlier experiment. Since then, this paradoxical pattern has persisted: despite robust theoretical expectations that evenness matters for functioning, empirical work yields inconsistent results depending on the system and how it is studied. Though the amount of empirical evidence has increased dramatically since—as shown by our reanalysis dataset (Box 2)—the role of evenness remains unclear. Recently, Alroy (2025) even argued for abandoning evenness, asserting that it is not a good “proxy for real-world processes” and does not show “strong ecological signal” when related to patterns of diversity or ecosystem functioning.

We suggest a way forward: evenness can and should play an expanded role in biodiversity research. Decades of theoretical research (e.g., Nijs & Roy 2000; Norberg *et al*. 2001; Rohr *et al*. 2016), including a recent contribution to the evenness debate (Chisholm 2026), have emphasized that evenness can indeed indicate mechanisms which control ecosystem functioning. Our synthesis of empirical evidence also suggests that evenness matters strongly in some systems. Nonetheless, we concede that the field lacks consistent expectations of when evenness should promote functioning. To avoid justified criticism that its foundational hypotheses are inconsistently applied, research on ecosystem functioning should explain why the effect of evenness is so context-dependent. In other words, we must distinguish the different mechanisms which drive evenness and their consequences for ecosystem functioning. We highlight four challenges to meeting this goal.

### 3.1. Challenge 1: Distinguishing different roles of evenness

To begin resolving the evenness paradox, researchers can distinguish effects previously conflated as “evenness–functioning relationships”. Fundamentally, evenness is a challenging independent variable to investigate: unlike richness, which can be held constant in a manipulative experiment, evenness necessarily changes as species’ performance and abundance develop during a study or during community assembly. Thus, it is crucial to consider where the evenness variation in a particular study originates. When studies directly prescribe initial community composition, evenness reflects transient community structure at the experiment’s outset, independently of species interactions. Indeed, the outcomes of direct evenness manipulation experiments differ significantly from those of other types of studies (Fig. 2a). When measured after species influence each other’s abundances, evenness instead captures information about species interactions—the focus of our framework. Here, we emphasize that evenness variation can originate from three distinct aspects of species interactions: (1) neutral variation in abundance, (2) fitness–function relationships, and (3) differential competitive impacts.

More broadly, theoretical work will continue to be crucial for linking community structure and ecosystem functioning—but to avoid apparent mismatch between theory and empirical evidence, future conceptual work should be clear about whether it encompasses direct, transient evenness manipulations (e.g., Lembrechts *et al*. 2018) or the equilibrium outcome of species interactions (the present framework and, e.g., Chisholm 2026; Rohr *et al*. 2016). Finally, we emphasize the importance of better relating these two disparate pictures, in light of quantitative advances (e.g., Ardichvili *et al*. 2026; Roy *et al*. 2019) which may help link transient and equilibrium evenness–functioning relationships.

### 3.2 Challenge 2: Measuring evenness consistently

Ecologists lack consensus on which evenness index to use in studies of ecosystem functioning. We caution that the proliferation of quantitative definitions may make it harder to discuss and synthesize findings—a version of the “Tower of Babel effect” noted in other ecological debates (Grimm & Wissel 1997; Herrando-Pérez *et al*. 2012; Lean 2019). Fortunately, our findings (Fig. 2c, Box 2) suggest that evenness–functioning relationships do not strongly depend on the choice of evenness index, in line with individual studies showing consistent results across evenness indices (e.g., Hordijk *et al*. 2023; Zhou *et al*. 2026). Indeed, comparing results for twelve previously used evenness metrics (Appendix S1) across our case studies, we found that the choice of evenness index did not affect the outcome of our theoretical simulations (Appendix S3, Fig. S3.1) and that different metrics yielded mostly consistent conclusions in the grassland experiment (Appendix S4, Figs. S4.2 and S4.3). Meanwhile, there is a tendency towards standardization: recent studies increasingly employ Hill’s evenness ^1^*E* (Hill 1973), which has been emphasized for its favorable theoretical characteristics (e.g., replication invariance *sensu* Chisholm 2026; but see Chao & Ricotta 2019; Jost 2010). Nonetheless, caution is warranted because metrics differ in their emphasis on rare species (Roswell *et al*. 2023) and in their relationship to other community properties. Accordingly, cross-study synthesis of evenness–functioning relationships is currently far from straightforward: existing evidence is split across several popular indices (e.g., Pielou’s *J*^′^, Simpson’s evenness, and only recently Hill’s evenness ^1^*E*; Fig. 2c). Illustrating this difficulty, one of the only cross-study reanalyses (Lewandowska *et al*. 2016) combined data from the NutNet experiment (Borer *et al*. 2014) with ∼15 additional studies, covering only a small fraction of published results.

Thus, future studies must provide enough information for cross-study synthesis. We echo calls for interoperability in biodiversity–ecosystem functioning research (Eisenhauer *et al*. 2019; Nadrowski *et al*. 2013) through increased sharing of direct information on community composition (e.g., abundance distributions or species-level biomasses). Otherwise, we recommend that future studies report multiple evenness indices—an important robustness check (Hordijk 2026) which has only rarely been implemented (e.g., Hordijk *et al*. 2023; Ma *et al*. 2021; Pelletier *et al*. 2017; Zhou *et al*. 2026). Looking forward, we point to the important role that meta-analysis has played in identifying the effect of richness on ecosystem functioning. Here, a clearly defined variable of interest (species richness) has enabled meta-analyses to precisely investigate the context-dependence of richness–functioning relationships, including studies on trophic level (O’Connor *et al*. 2017), ecosystem type (Chen *et al*. 2025), environmental drivers (Baert *et al*. 2018; Hong *et al*. 2022; Sasaki *et al*. 2026), and time (Zheng *et al*. 2024). We are hopeful that quantitative synthesis, combined with conceptual advances such as our functional coexistence framework, will eventually provide a similarly high-resolution picture of how evenness–functioning relationships vary across environmental contexts.

### 3.3. Challenge 3: Matching real-world diversity and time scales

Our current understanding of evenness–functioning relationships may not always match the natural systems we wish to understand and manage. The majority of evidence we reviewed comes from relatively low-diversity systems (about 30 species or fewer; Fig. 2e) studied experimentally over short time scales (often one or two growing seasons; Fig. 2f) or observed at a single time point (Appendix S2). Even for semi-managed grasslands, the focus of most biodiversity–ecosystem functioning research, these characteristics may not be representative of real-world systems. Natural communities similar to experimental sites may contain over 40 species per m^2^ (Hopp & Dengler 2015; Tilman 2000), and this figure may be as high as 82 species per m^2^ in some exceptional grasslands (Chytrý *et al*. 2015). Meanwhile, evidence from longitudinal studies suggests that the relationship between evenness and productivity can change over time (Fig. 6a; Mulder *et al*. 2004; Norberg *et al*. 2001; Shovon *et al*. 2022). Beyond grasslands, our understanding may be even less representative: for instance, experimental work in hyperdiverse systems such as bacterial communities and in long-lived species such as trees rarely encompasses the full range of diversity or time scales relevant for ecosystem functioning. Indeed, in a global observational study, Hordijk *et al*. (2023) provided evidence that richness can change the nature of evenness–functioning relationships: evenness had a more positive relationship with productivity in species-rich forests (particularly in the tropics). Accordingly, we stress the importance of studying evenness–functioning relationships in highly diverse systems and over longer time scales. Alongside further long-term manipulative experiments in species-rich systems, researchers could study evenness–functioning relationships using existing datasets: for instance, from long-running grassland biodiversity experiments (e.g., Roscher *et al*. 2004; Tilman *et al*. 2001) or from highly diverse model microbial communities (e.g., Chang *et al*. 2023).

### 3.4. Challenge 4: Identifying and quantifying mechanisms

To date, empirical research linking community structure to ecosystem functioning has largely been descriptive. This reflects the scarcity of quantitative tools for identifying drivers of evenness–functioning relationships. For instance, a third of the studies we reviewed posited no mechanistic explanation at all for their evenness–functioning findings (Appendix S2). Even when studies did invoke some mechanism, this often involved verbal links to the mass-ratio or complementarity hypotheses. Going beyond qualitative connections, Polley *et al*. (2003) and Schmitz *et al*. (2013) empirically related the selection and complementarity partition of Loreau & Hector (2001) to evenness—nonetheless, as acknowledged by Loreau *et al*. (2012), these components “do not themselves correspond to particular biological mechanisms” (see also Clark *et al*. 2019). Meanwhile, separate analyses of traits (Ma *et al*. 2022; van der Sande *et al*. 2024), measurements of resource use (Mattingly *et al*. 2007), and multivariate approaches accounting for environmental covariates (Hordijk *et al*. 2023; Lewandowska *et al*. 2016) have occasionally been used to identify potential drivers of evenness effects. Nonetheless, no general principles exist to clarify when we should expect positive, neutral, or negative evenness–functioning relationships. Furthermore, as biodiversity research broadens its focus to incorporate multiple ecosystem functions (Hector & Bagchi 2007), it is unclear whether conclusions based on productivity (the majority of our reviewed evidence) will generalize to other functional outcomes.

Our findings provide a hopeful outlook on the challenge of linking community structure to ecosystem functioning. On the one hand, the direction of evenness–productivity relationships varies systematically depending on organism group and methodology. On the other hand, we find that patterns of evenness emerge from species interactions in exactly three ways: species abundances can vary due to fitness–function relationships, neutral variation in abundance, or differential competitive impacts. Depending on which of these processes predominates, our functional coexistence framework predicts positive, neutral, or negative evenness–functioning relationships. Thus, we highlight a single guiding question for future research—do species which contribute more to functioning perform better or worse under competition? We posit that the answer to this question can resolve the context-dependence of evenness effects. Ecosystems where positive evenness–functioning relationships seem common—for instance, bacterial communities and some plant systems—may be more likely to show negative relationships between competitive ability and functioning. Indeed, classic evidence in plant (Montgomery 1912) and microbial (Kurihara *et al*. 1990) systems supports the existence of such competition–functioning tradeoffs. Moving forward, empirical research can apply this tradeoff-focused perspective (Wan *et al*. 2025) to identify whether the drivers of evenness vary with community type or environmental context. Here, we emphasize the immense value that theoretical tools can add to empirical research on ecosystem functioning. As we show in a case study applying our framework to experimental data, explicit models of population dynamics capture the mechanisms driving both evenness and ecosystem functioning—namely, the interactions between species. Combined with emerging mathematical tools for quantifying competitive ability in real communities (Ardichvili *et al*. 2026; Godwin *et al*. 2020), this synthesis between experiment and theory can therefore resolve long-standing inconsistencies in evenness–functioning relationships. Thus, after over two decades of study, evenness is finally poised to play a more central role in biodiversity–functioning research.

## Acknowledgments

We are grateful to Po-Ju Ke and Adam Clark for discussions on the functional coexistence framework and suggestions for improving the manuscript. Additionally, we thank Anny Chung, Wayne Liang, and members of the Ke Lab for their valuable feedback on an early draft of the text. JW is supported by a postdoctoral subsidy from the NTU Office of Research and Development (114L4000-1) and an FWF ESPRIT Fellowship. This research was funded in whole or in part by the Austrian Science Fund (FWF) [10.55776/ESP4321625]. For open access purposes, the author has applied a CC BY public copyright license to any author-accepted manuscript version arising from this submission.

## Data accessibility

All code and inputs required for the simulations and re-analyses in this manuscript are publicly available at https://github.com/joe-wan/evenness-productivity-code/ and archived on Zenodo (10.5281/zenodo.25310646).

## Appendix S1. measuring evenness

In this appendix, we provide an overview of the evenness indices which, according to our literature reanalysis, have been used to quantify evenness–functioning relationships.

### S1.1. Notation for diversity indices

As in our main text, we follow the notation of Tuomisto (2012) for diversity indices when possible. Begin by denoting the *q*-th Hill number as

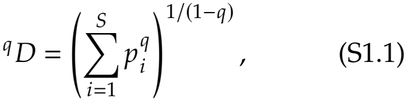

where *p*_*i*_ is the relative abundance of species *i* and *S* is the total number of species. When *q* = 1, this expression is undefined; we can fill in this discontinuity by defining the special case:

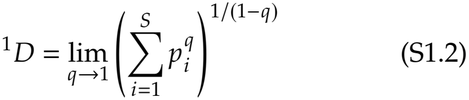

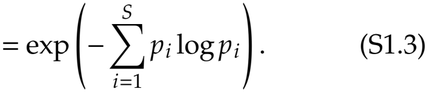

From the last expression, it follows that ^1^ *D* is simply the exponential of the Shannon entropy *H*^′^. Many commonly used definitions of evenness are obtained by correcting a diversity index for richness. For instance, a general class of evenness indices denoted ^*q*^*E* by Tuomisto (2012) is defined as

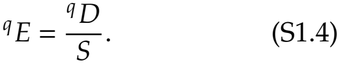

### S1.2. Evenness metrics from the literature

Table S1.1 summarizes all distinct evenness indices we identified in our dataset of 118 studies. First and second are closely related groups of indices based on ^1^ *D* (the exponential of the Shannon entropy) or on ^2^ *D* (Simpson diversity, the inverse of Simpson’s index), respectively. Third, a couple of evenness indices directly quantify the spread of species’ relative abundances: the variance and range of the log-transformed relative abundances give *E*_var_ (Smith & Wilson 1996) and *E*_*c*_ (Whittaker 1972), respectively, while the Gini index *G* and Camargo (1992)’s closely related *E*^′^ quantify species’ average pairwise abundance differences. Fourth, measures based on the rank– abundance relationship are occasionally used: its slope has been directly used to design evenness treatments (*b*), and a related slope forms the basis of Smith & Wilson (1996)’s *E*_*Q*_. Finally, a couple of measures do not fit in any of these groups, notably including Villéger *et al*. (2008)’s functional evenness FEve and the taxonomic evenness measure *O* (Bulla 1994) upon which it is based. In the following sections, we provide additional mathematical details on the calculation and interpretation of these indices, as well as their relationships to one another.

### S1.3. Simpson evenness measures

We categorized four distinct Simpson-based evenness metrics, constituting the second most frequently used group of metrics. In the main text visualizations and analysis, we treat these definitions under a single “Simpson” category due to the difficulty of distinguishing the variants. For instance, two distinct metrics, ^2^*E* and *E*_1−*D*_, are reported as “Simpson evenness,” sometimes without giving a specific formula (the counts in Table S1.1 reflect our best-effort reconstruction of the particular calculations in ambiguous studies). Meanwhile, the other two metrics are often invoked without mentioning their close relationship to Simpson diversity.

#### Probability of interspecific encounter

PIE was defined by Hurlbert (1971, as Δ_2_) as a measure of the probability that two randomly drawn individuals belong to different species; from the formula, we see that 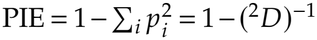. Indeed, this metric is sometimes known as the Gini–Simpson index (Rao 1982; Tuomisto 2012), named after Gini (1912, who used this exact form) and Simpson (1949, who used its complement 1/^2^*D*). Strictly speaking, PIE is an index of diversity, but we include it in our analysis because the 2 studies which apply it specifically interpret it in light of evenness patterns.

#### Kirwan’s index and E_1−D_

Meanwhile, Kirwan *et al*. (2007)’s index

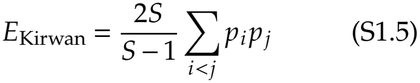

is identical to the Simpson index *E*_1−*D*_; we tabulate it separately for two reasons. First, the identity is not immediately obvious when inspecting the formula, and neither Kirwan *et al*. (2007), subsequent reviews (e.g., Chao & Ricotta 2019; Kvålseth 2015; Tuomisto 2012), nor the other 5 studies in our analysis citing the definition mentioned the equivalence. Second, Kirwan *et al*. (2007) use the experiment-level maximum species count as *S*, not realized or planted richness (i.e., excluding extinct and/or non-planted species) as is typically done with other evenness metrics. To see that *E*_Kirwan_ = *E*_1−*D*_, begin with the fact that *p*_1_ + *p*_2_ + · · · + *p*_*S*_ = 1. Squaring both sides, we can write

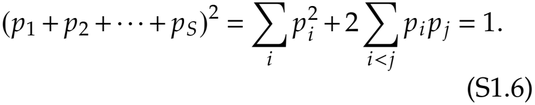

Then the sum 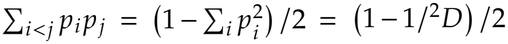. This gives, as required, that

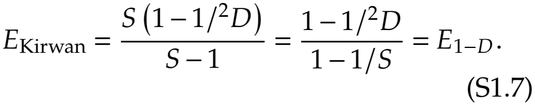

### S1.4. Gini and Camargo indices

In the table, we classify Gini (1912)’s index *G* as an index of variation and note that it is related to Camargo (1992)’s *E*^′^. We show here how the Gini index measures pairwise differences in abundance across the community and how it relates to *E*^′^. Though *G* is often defined in terms of cumulative distributions (Lorenz curves), it can also be written for a species abundance distribution in terms of species’ relative abundances and ranks. Letting *r*_*i*_ be the rank of species *i* (with 1 for the most abundant species and *S* for the least abundant), Chao & Ricotta (2019) write

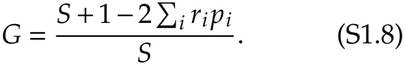

Consider the sum ∑_*i*<*j*_ |*p*_*i*_ − *p*_*j*_|; written out in full, this is 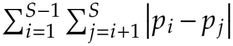. We can neglect the case where *i* = *j* since these terms are zero; accordingly, we note this sum is half of the total absolute pairwise deviation of relative abundances,

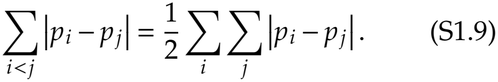

Now, let us write this sum in terms of species abundance ranks. If *p*_*i*_ *> p*_*j*_, the term in the summation is simply the expression inside the absolute value *p*_*i*_ − *p*_*j*_, and otherwise, it is *p*_*j*_ − *p*_*i*_. In other words, the greater abundance gets a positive sign and the lesser one a negative sign. A given species *i* appears in *S* − 1 unordered pairs; of these, *S* − *r*_*i*_ are positive occurrences and *r*_*i*_ − 1 are negative. Thus, we can reduce the pairwise sum to a single summation,

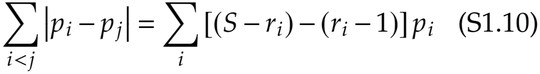

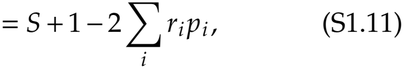

where we have used ∑_*i*_ *p*_*i*_ = 1. This is simply the numerator of eq. (S1.8). Thus, we conclude that

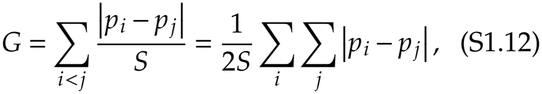

so *G* is half of the total absolute pairwise deviation of relative abundances, divided by species richness *S*. We can also note accordingly that Camargo (1992)’s *E*^′^ = 1 − *G*.

### S1.5. Rank–abundance slope

Although the rank–abundance slope *b* is included here for completeness, the main text analyses do not count it as an evenness index because it was only used to generate discrete evenness treatments (e.g., high or low) which were then compared categorically. Thus, Table S1.1 lists 16 metrics, compared with the 15 evenness indices counted in the main text.

### S1.6. Functional evenness

We included Villéger *et al*. (2008)’s functional evenness, FEve, because it is widely used and interpreted in light of the complementarity and mass-ratio hypotheses. However, we note that it differs from the other indices because it is not purely a metric of taxonomic evenness. Rather, Villéger *et al*. (2008) calculate FEve for a multidimensional trait space using sophisticated methods from graph theory. Nonetheless, its definition reveals that it is indeed closely related to a measure of taxonomic evenness, Bulla (1994)’s *O*. For *S* species in an *n*-dimensional trait space, construct a minimum spanning tree of *S* − 1 edges connecting pairs of species. Then, calculate abundance-weighted trait distances between the pairs of species connected by each edge: for edge *i* = 1, …, *S*− 1 connecting species *j* and *k*, define a value

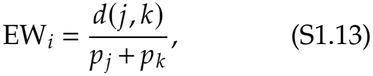

where *d*(*j, k*) is the Euclidean distance between species *j* and *k* in trait space. EW_*i*_ is high when the species are functionally dissimilar or low in abundance. Normalizing these values by their total ∑_*i*_ EW_*i*_, we can then calculate Bulla (1994)’s *O* treating the scaled values (which sum to 1) as if they were relative abundances:

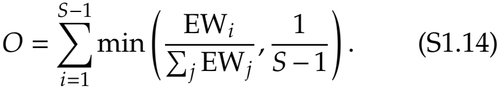

The minimum value of *O* occurs in the maximally uneven assemblage where all but one EW_*i*_ are infinitesimal, giving an *O* value of 1/(*S* − 1), and the maximum value (realized in a perfectly even assemblage) is 1. The final functional evenness index is obtained by standardizing *O* by these values, as originally suggested by Bulla (1994):

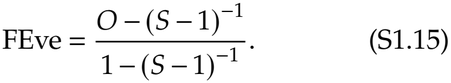

**Table S1.1.**
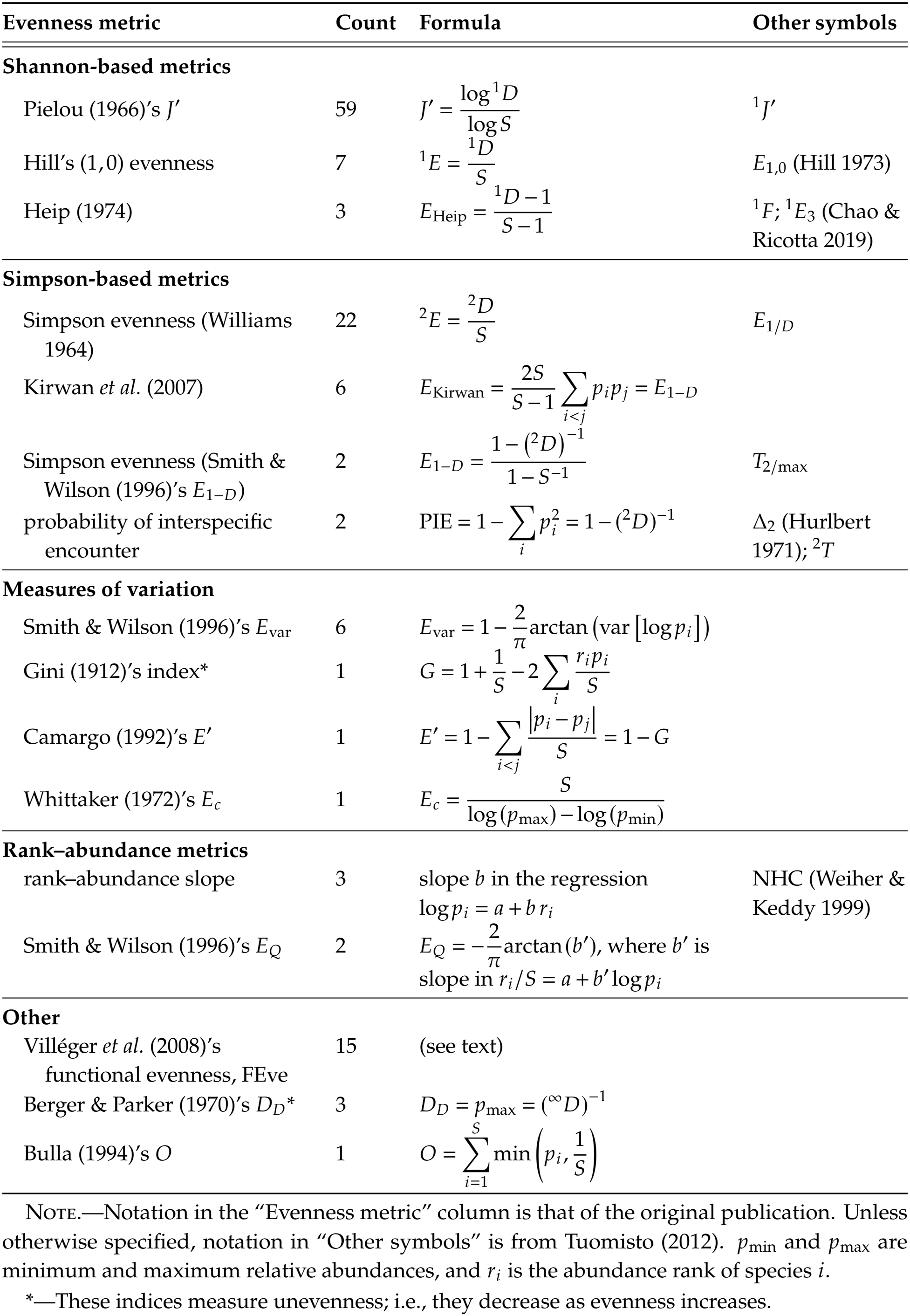
Evenness metrics from the literature.

| **Evenness metric** | **Count** | **Formula** | **Other symbols** |
|---|---|---|---|
| **Shannon-based metrics** |  |  |  |
| Pielou (1966)’s *J′* | 59 | $J' = \frac{\log {}^1D}{\log S}$ | <sup>1</sup>*J′* |
| Hill’s (1,0) evenness | 7 | $^1E = \frac{^1D}{S}$ | *E*<sub>1,0</sub> (Hill 1973) |
| Heip (1974) | 3 | $E_{\text{Heip}} = \frac{^1D - 1}{S - 1}$ | <sup>1</sup>*F*; <sup>1</sup>*E*<sub>3</sub> (Chao & Ricotta 2019) |
| **Simpson-based metrics** |  |  |  |
| Simpson evenness (Williams 1964) | 22 | $^2E = \frac{^2D}{S}$ | *E*<sub>1/*D*</sub> |
| Kirwan *et al.* (2007) | 6 | $E_{\text{Kirwan}} = \frac{2S}{S - 1} \sum_{i<j} p_i p_j = E_{1-D}$ |  |
| Simpson evenness (Smith & Wilson (1996)’s *E*<sub>1−*D*</sub>) | 2 | $E_{1-D} = \frac{1 - \left({}^2D\right)^{-1}}{1 - S^{-1}}$ | *T*<sub>2/max</sub> |
| probability of interspecific encounter | 2 | $\text{PIE} = 1 - \sum_i p_i^2 = 1 - ({}^2D)^{-1}$ | Δ<sub>2</sub> (Hurlbert 1971); <sup>2</sup>*T* |
| **Measures of variation** |  |  |  |
| Smith & Wilson (1996)’s *E*<sub>var</sub> | 6 | $E_{\text{var}} = 1 - \frac{2}{\pi} \arctan\left(\text{var}\left[\log p_i\right]\right)$ |  |
| Gini (1912)’s index* | 1 | $G = 1 + \frac{1}{S} - 2 \sum_i \frac{r_i p_i}{S}$ |  |
| Camargo (1992)’s *E′* | 1 | $E' = 1 - \sum_{i<j} \frac{\|p_i - p_j\|}{S} = 1 - G$ |  |
| Whittaker (1972)’s *E<sub>c</sub>* | 1 | $E_c = \frac{S}{\log(p_{\text{max}}) - \log(p_{\text{min}})}$ |  |
| **Rank–abundance metrics** |  |  |  |
| rank–abundance slope | 3 | slope *b* in the regression log *p<sub>i</sub>* = *a* + *b* *r<sub>i</sub>* | NHC (Weiher & Keddy 1999) |
| Smith & Wilson (1996)’s *E<sub>Q</sub>* | 2 | $E_Q = -\frac{2}{\pi} \arctan(b')$, where *b′* is slope in *r<sub>i</sub>*/*S* = *a* + *b′* log *p<sub>i</sub>* |  |
| **Other** |  |  |  |
| Villéger *et al.* (2008)’s functional evenness, FEve | 15 | (see text) |  |
| Berger & Parker (1970)’s *D<sub>D</sub>*\* | 3 | *D<sub>D</sub>* = *p*<sub>max</sub> = (<sup>∞</sup>*D*)<sup>−1</sup> |  |
| Bulla (1994)’s *O* | 1 | $O = \sum_{i=1}^{S} \min\left(p_i, \frac{1}{S}\right)$ |  |

Note.—Notation in the “Evenness metric” column is that of the original publication. Unless otherwise specified, notation in “Other symbols” is from Tuomisto (2012). *p*<sub>min</sub> and *p*<sub>max</sub> are minimum and maximum relative abundances, and *r<sub>i</sub>* is the abundance rank of species *i*.
\*—These indices measure unevenness; i.e., they decrease as evenness increases.

## Appendix s2. Literature survey of evenness–functioning relationships

We provide detailed methods on our reanalysis of results from the evenness–functioning literature, including study selection, coding of results and metadata, and statistical analyses. The full dataset is available as a CSV input file for the analysis in the code repository at https://github.com/joe-wan/evenness-productivity-code/ (10.5281/zenodo.25310646).

### S2.1. Literature search

We searched Google Scholar for the query “(evenness OR dominance) AND (“ecosystem function*” OR biomass OR productivity)” and screened the results for studies reporting a relationship between evenness and ecosystem functioning (see inclusion criteria below). We supplemented this systematic search with additional references from previous reviews and quantitative syntheses on evenness–functioning relationships: Hillebrand *et al*. (2008), Lewandowska *et al*. (2016), and Rohr *et al*. (2016). All queries were last updated with results from September 4, 2026, and screened manually for relevance to our inclusion criteria (see below), yielding a total of 118 empirical studies investigating evenness–functioning relationships (Table S2.2). Table S2.3 provides a summary of studies besides primary empirical sources: theoretical, conceptual, review, and meta-analysis studies which were not included in our quantitative analysis.

#### Inclusion criteria

In order to describe and summarize evenness–productivity research as comprehensively as possible, we applied broad inclusion criteria. Namely, we included studies from natural and managed ecosystems that investigated a relationship between evenness and a measure of ecosystem functioning (e.g., biomass, productivity, nutrient cycling, or ecosystem services such as pollination). We did not attempt to distinguish whether reported relationships were causal. However, we limited our dataset to functions carried out within the trophic level of the focal taxonomic group (e.g., plant evenness vs. primary productivity) or related to breakdown of biomass from the focal organisms (e.g., plant evenness vs. leaf litter decomposition). When multiple taxonomic groups or functions were reported, we only retained them when they met this criterion (e.g., phytoplankton, but not zooplankton, evenness vs. primary productivity).

### S2.2. Coding of studies

#### Study type

For our main analysis (Table S2.2), we coded empirical studies as `study.type = experimental` when they assembled artificial communities (e.g., micro- or mesocosms) or when they applied some manipulation affecting community structure. Other empirical studies were coded as `observational`; note this also included cases where some experimental assay (e.g., *in situ* litter bags) was applied to measure functioning in a natural community. Papers outside the primary empirical literature are also included in the dataset, but not used in the main analysis; we provide these separately in Table S2.3. Studies were coded as `study.type = metaanalysis` when they reported a reanalysis of disparate previously published studies (not including standardized cross-site studies, for which publications were counted as `experimental` or `observational` along with other primary literature). Finally, study types containing no empirical data were `review` for narrative reviews, `theoretical` for studies reporting quantitative evenness–functioning relationships based on mathematical models, and `conceptual` for articles proposing verbal hypotheses for evenness–functioning relationships.

#### Study setting

For experimental studies, we coded `study.setting = field` when the experiment was conducted in a natural outdoor environment, `greenhouse` when the experiment was conducted in a semi-controlled plant growth facility, and `laboratory` when it was conducted in a completely controlled indoor environment such as a growth chamber or incubator.

#### Organism

We coded the focal taxonomic group of each study under `organism`; when the focal community was mixed, we considered the dominant taxonomic group (e.g., `organism = macroalgae` for a macroalgae-dominated intertidal system where sessile animals were also present). For analysis, we then categorized these taxonomic groups more broadly as `organism.group = plants` (terrestrial plants or aquatic macrophytes), `phytoplankton`, `animals`, `bacteria`, `fungi`, `lichens`, or `macroalgae`; the last three categories were grouped as `other` for visualization (but remain distinct in the dataset and analysis). *Study length and number of measurements*.*—*We estimated the duration of each study in days (`study.length`). For experimental studies, this period reflected the time between establishment of artificial communities (e.g., planting of plots) or experimental treatment (e.g., removal of individuals) and the last measurement of the functional response. For observational studies, this was instead the time between the first and last repeated functional measurements (e.g., annual surveys of primary productivity); note cross-sectional studies (e.g., a field campaign over multiple seasons with each site measured only once) were coded as `study.length = 0`. The maximum number of longitudinal measurements of the functional response was recorded as `n.measurements`; note this does not include repeated measurements which were summarized into a single outcome (e.g., `n.measurements = 1` for four biomass harvests combined into a single productivity value).

#### Maximum and species pool richness

We recorded the maximum number of species present in any community within each study as `richness.maximum` and the total number of species present across all communities as `richness.species.pool`, visually estimating from figures when necessary. Most studies used species as their taxonomic unit for richness and evenness, but we retained the original taxonomic resolution of the study even when it was not at the species level (e.g., morphotypes, genera, strains, operational taxonomic units, or functional types).

**Figure S2.1.**
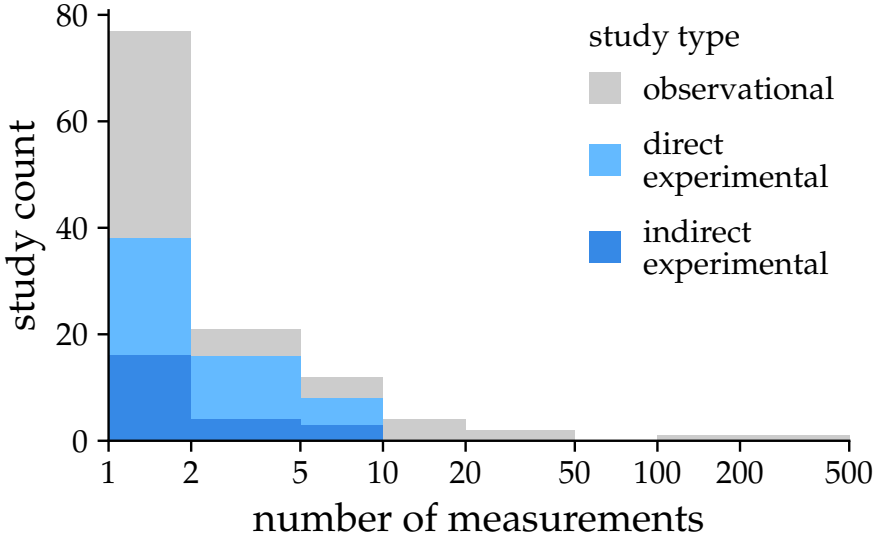
Variation in number of measurements. Following Fig. 2 in the main text, we use a histogram to show how the number of measurements (*x*-axis, logarithmic) varies by study type. The value at each tick is included in the bar to its right, such that the leftmost bars show the number of studies with exactly 1 measurement.

#### Evenness treatment and index

We coded each experimental study as `evenness.treatment = direct` if it directly modified species’ relative abundances to achieve different levels of evenness (e.g., through planting or removal of individuals), and `indirect` if it manipulated some other factor (e.g., disturbance, nutrient addition, or herbivory) that indirectly affected evenness. Biodiversity experiments which varied species’ presence or absence in a community, but not their relative abundances, were also coded as `indirect`. Evenness indices were recorded under `evenness.index` according to the standardized nomenclature in Appendix S1.

#### Functioning measure

We standardized the functional responses considered by each study, coded in the variable `function.measure`. In particular, we applied consistent definitions to distinguish between biomass and productivity, which have often been used interchangeably in the literature. In non-woody systems with discrete growth seasons, we coded biomass measurements (e.g., a single harvest at peak annual biomass, or multiple harvests summed over a single growth season) as `function.measure = productivity` regardless of the terminology used in the original study. Since annual measures of cover are also used as a proxy for biomass in herbaceous plant systems (Stevens & Carson 2001), we also coded these as `productivity`. In forest `systems`, we distinguished measures of biomass stock (e.g., tree basal area or allometrically estimated wood volume) from measures of productivity (e.g., annual change in wood volume or remotely sensed net primary productivity), coded as `standing biomass` and `productivity`, respectively. Similarly, in phytoplankton systems, we distinguished measures of standing biomass (e.g., total biovolume) from measures of productivity (e.g., measures of photosynthetic rate such as oxygen production), coded as `standing biomass` and `productivity`, respectively. For consumer communities, measures of total biomass stock were coded as `function.measure = secondary production` regardless of the terminology used in the original study. Beyond these biomass-related distinctions, other measures of ecosystem functioning were coded as `function.measure = nutrient cycling` (usually nitrogen cycling, e.g., nitrification), `resource use efficiency` (i.e., biomass or productivity per unit nutrient, or direct measures of nutrient uptake, e.g., light interception efficiency), `decomposition` (e.g., litter mass loss rate), `respiration` (e.g., community respiration via gas fluxes), `other carbon cycling` (e.g., particulate organic matter flux, lipid production), `temporal stability` (e.g., the variability of biomass or productivity over time), `multifunctionality` (typically an average of multiple functions), `pollination` (e.g., fruit set or seed set), and `pest control` (e.g., predation rates or reduction of crop pest populations). A few functional responses outside these categories (e.g., `filter performance`) were retained in the dataset but treated as other for analysis and visualization. For the grouped visualization and analysis, we combined productivity, standing biomass, secondary production, and resource use efficiency into a single productivity category. Categories represented by at most two studies were pooled into `other`.

#### Direction

We coded the evenness–functioning relationship reported by each study as `relationship = positive` if the study reported a significant positive effect of evenness on functioning, `negative` if it reported a significant negative effect, and `neutral` if it reported no significant effect. When the original study reported variability in the direction of the evenness–functioning relationship (e.g., for different times, sites, or response variables), we recorded the overall relationship as `variable`, except in the case where the study separated communities by dominant species identity and reported varying directions, in which case we recorded the relationship as `species-dependent`. Nonetheless, since the distinction between `neutral`, `variable`, and `species-dependent` relationships was sometimes ambiguous, we combined these categories for analysis and visualization. When the study tested evenness–functioning relationships via multiple statistical methods, we made an effort to code the more direct result (e.g., coding the result of bivariate regressions rather than a structural equation model with other covariates).

#### Proposed mechanism

Finally, we identified verbal or quantitative explanations for the reported evenness–functioning relationships, coded in `proposed.mechanism`. Studies which directly invoked classic explanations for diversity–functioning relationships were coded as such: we coded `selection` (Loreau & Hector 2001) and `complementarity` (Loreau & Hector 2001) when these terms were explicitly mentioned or when Loreau & Hector (2001)’s additive partitioning was calculated and used to explain outcomes. Studies directly citing or paraphrasing Grime (1998)’s hypothesis that the properties of dominant species determine ecosystem functioning were coded as `mass-ratio`. The sampling effect (Loreau 1998), later reformulated as a special case of selection (Loreau & Hector 2001), was kept distinct as `sampling`. However, we separately coded studies which used similar arguments without directly invoking classic hypotheses. Studies identifying particular characteristics of dominant species which may have driven differences in functioning were coded as `identity of the dominant species`. When authors discussed differences in resource use or habitat using terms such as “niche” or “resource partitioning” without invoking complementarity, we coded these as `niche differentiation`. Facilitative processes, including terms such as “synergistic” or “positive interactions”, were coded as `facilitation`. Finally, a small number of explanations fell outside these major categories (e.g., `functional redundancy`, `dominance-resistance`) and were retained in the coding, but treated as `other` for visualization and analysis.

**Table S2.1.** Proposed mechanisms for evenness–functioning relationships.

| **Mechanism** | **Total** | **Positive** | **Negative** |
|---|---|---|---|
| **Mass-ratio and related explanations** | **50** | **3 (6%)** | **30 (60%)** |
| identity of the dominant species | 31 | 1 (3%) | 19 (61%) |
| selection (Loreau & Hector 2001) | 14 | 1 (7%) | 11 (79%) |
| mass-ratio (Grime 1998) | 13 | 1 (8%) | 7 (54%) |
| sampling (Loreau 1998) | 7 | 1 (14%) | 4 (57%) |
| **Complementarity and related explanations** | **36** | **21 (58%)** | **2 (6%)** |
| complementarity (Loreau & Hector 2001) | 27 | 15 (56%) | 2 (7%) |
| facilitation | 9 | 7 (78%) | 0 (0%) |
| niche differentiation | 7 | 5 (71%) | 0 (0%) |
| **Other** | **2** | **0 (0%)** | **2 (100%)** |
| dominance–resistance (Mouillot *et al.* 2005) | 1 | 0 (0%) | 1 (100%) |
| functional redundancy (Mancuso *et al.* 2023) | 1 | 0 (0%) | 1 (100%) |
| **None** | **40** | **10 (25%)** | **10 (25%)** |

Note.—“Total” gives the number of studies invoking each mechanism or category of mechanisms (these do not sum to the total because studies could be coded for multiple mechanisms). “Positive” and “Negative” give the number (and percentage of all studies invoking that mechanism) reporting positive or negative evenness–functioning relationships, respectively.

### S2.3. Supplementary methods and results

#### Statistical methods

All analyses were conducted in R. The bulk of our statistical analysis used a logistic regression framework: we modelled the probability of a positive or negative evenness–functioning relationship using a binomial generalized linear model with a logit link function. Study type, organism group, evenness index, and function measure were used as categorical predictors, while study length and maximum richness were log-transformed and used as continuous predictors. Confidence intervals for percentages were constructed using profile-likelihood intervals for the generalized linear model parameters, back-transformed to probabilities. Overall significance *p*-values were calculated using likelihood ratio tests; when accounting for study type, we fitted models including the focal predictor, study type, and their interaction, and report the likelihood-ratio test for the focal predictor. Pairwise post hoc comparisons were conducted using two-sided Wald tests without adjustment.

#### Proposed mechanisms

We identified 9 types of explanations for evenness–functioning relationships, summarized in Table S2.1. However, in over a third of the studies (40 studies; 34%), we were not able to identify any mechanistic explanation of observed evenness–functioning relationships. Except for two studies proposing unique hypotheses (“Other”), all explanations fell into the two classic mechanisms discussed in the main text: first, mass-ratio and selection-related mechanisms involving the identity and abundance of species, and second, complementarity-related mechanisms (*sensu* Barry *et al*. 2019). Furthermore, mass-ratio and complementarity-based explanations were invoked consistently with their traditionally hypothesized directions of evenness–productivity relationships. Among studies invoking mass-ratio explanations, results more often than not involved negative evenness–productivity relationships (60%) and those mentioning complementarity-related mechanisms usually involved positive relationships (58%); only rarely were these mechanisms mentioned for the opposite relationships. This consistency reflects how, rather than representing predictive hypotheses, these explanations were almost always invoked post hoc to explain observed results.

**Table S2.2.**
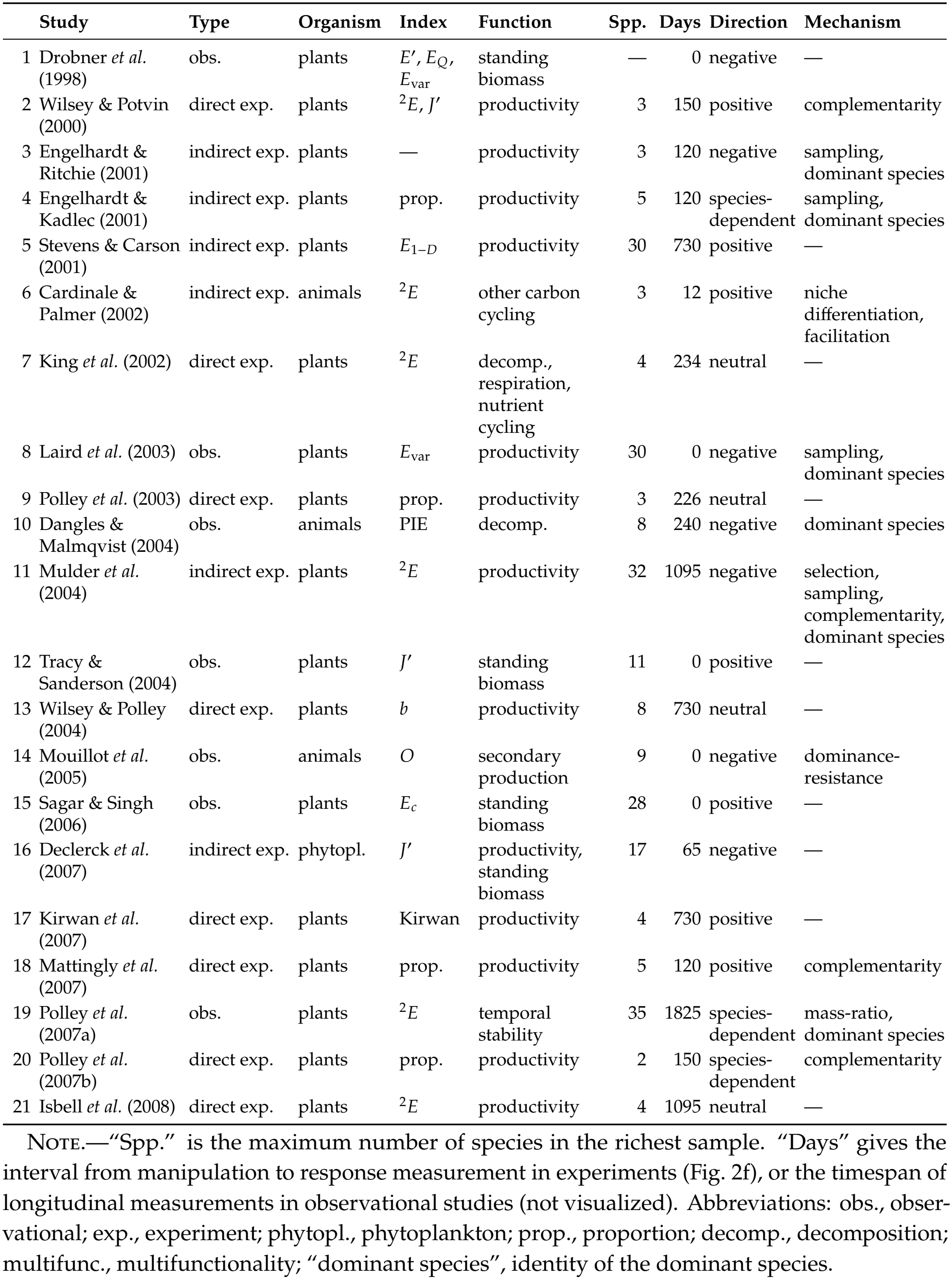
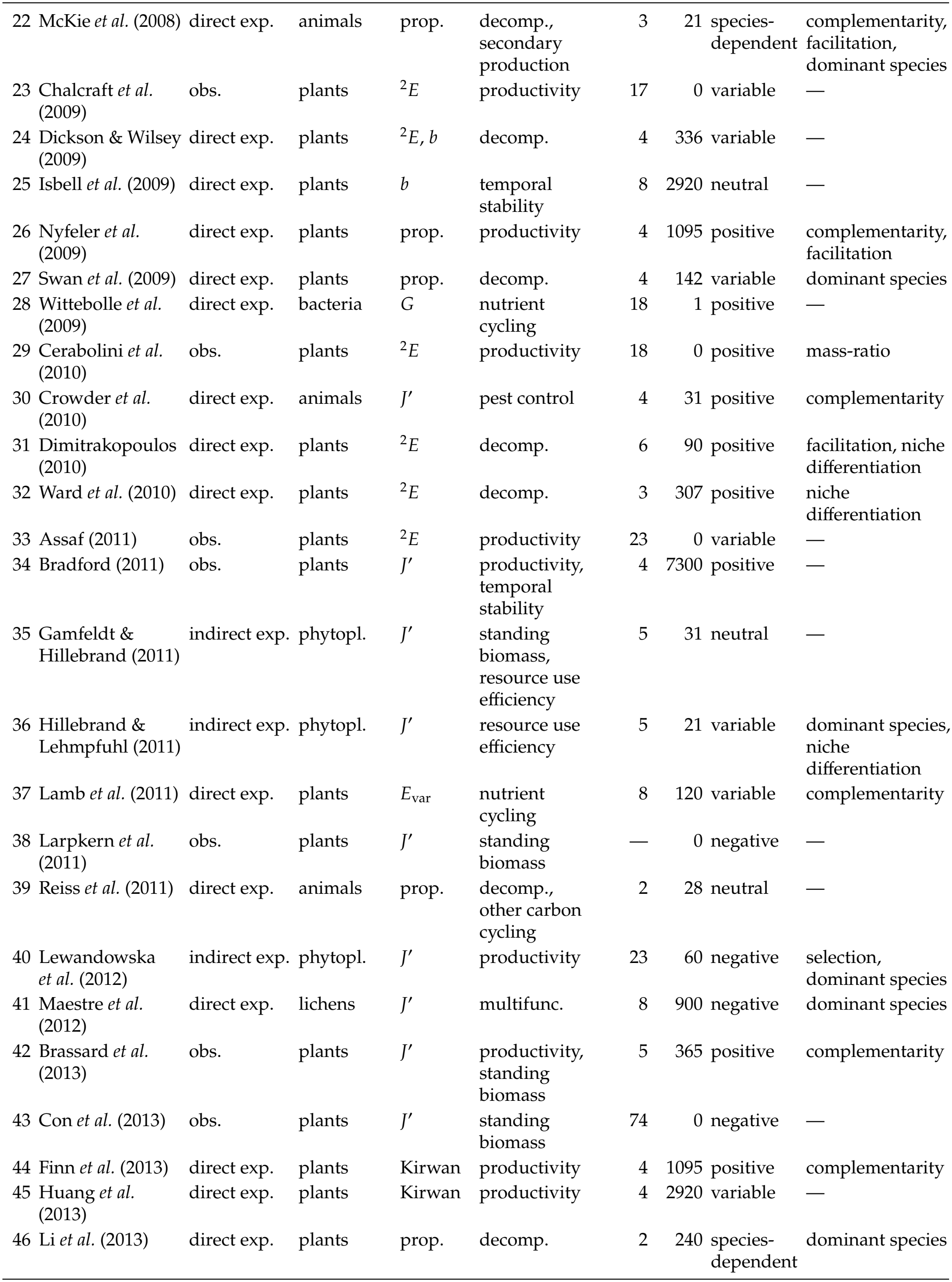
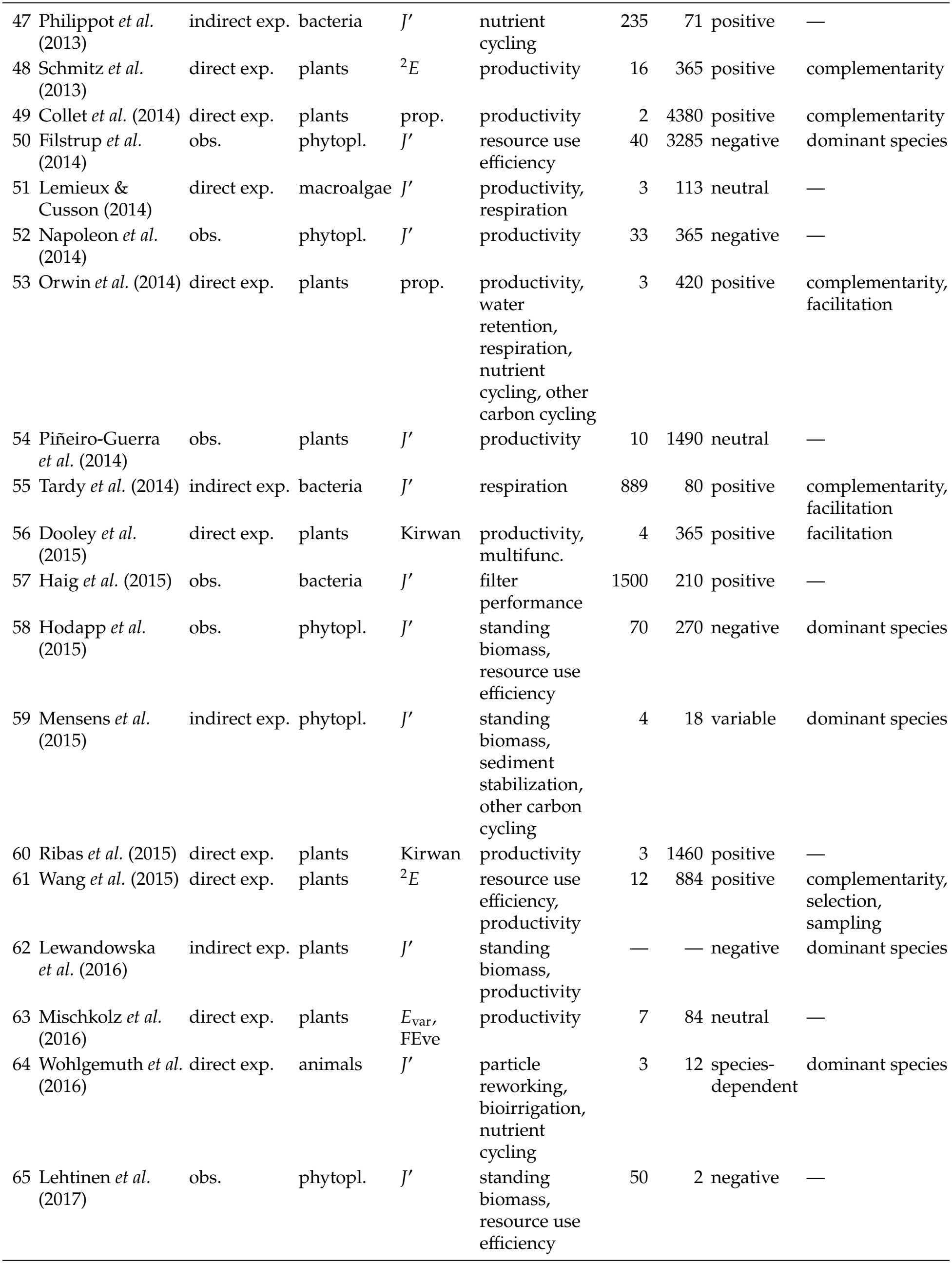
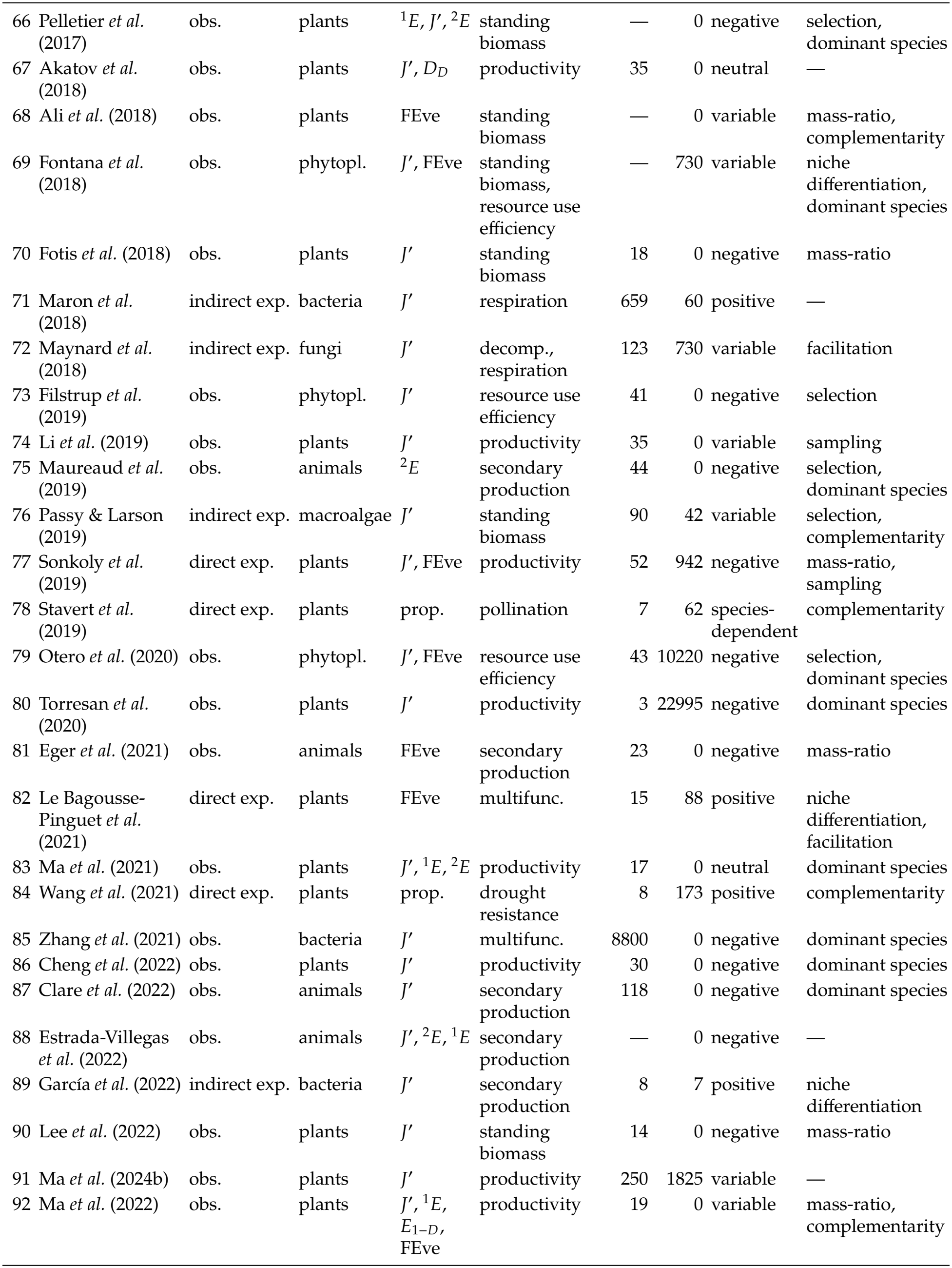
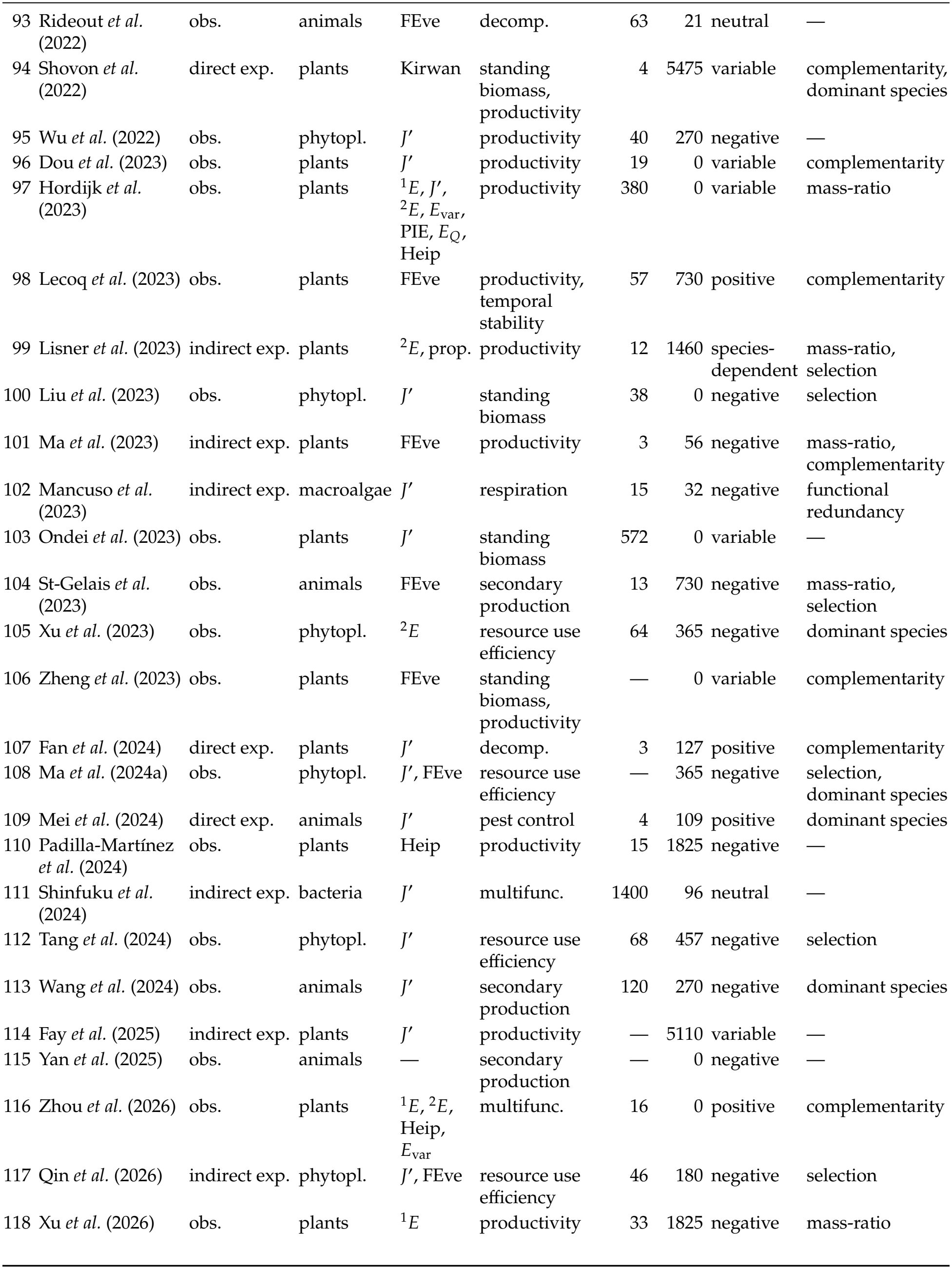
Empirical studies of evenness–functioning relationships.

|  | **Study** | **Type** | **Organism** | **Index** | **Function** | **Spp.** | **Days** | **Direction** | **Mechanism** |
|---|---|---|---|---|---|---|---|---|---|
| 1 | Drobner *et al.* (1998) | obs. | plants | *E*′, *E*<sub>*Q*</sub>, *E*<sub>var</sub> | standing biomass | — | 0 | negative | — |
| 2 | Wilsey & Potvin (2000) | direct exp. | plants | <sup>2</sup>*E*, *J*′ | productivity | 3 | 150 | positive | complementarity |
| 3 | Engelhardt & Ritchie (2001) | indirect exp. | plants | — | productivity | 3 | 120 | negative | sampling, dominant species |
| 4 | Engelhardt & Kadlec (2001) | indirect exp. | plants | prop. | productivity | 5 | 120 | species-dependent | sampling, dominant species |
| 5 | Stevens & Carson (2001) | indirect exp. | plants | *E*<sub>1−*D*</sub> | productivity | 30 | 730 | positive | — |
| 6 | Cardinale & Palmer (2002) | indirect exp. | animals | <sup>2</sup>*E* | other carbon cycling | 3 | 12 | positive | niche differentiation, facilitation |
| 7 | King *et al.* (2002) | direct exp. | plants | <sup>2</sup>*E* | decomp., respiration, nutrient cycling | 4 | 234 | neutral | — |
| 8 | Laird *et al.* (2003) | obs. | plants | *E*<sub>var</sub> | productivity | 30 | 0 | negative | sampling, dominant species |
| 9 | Polley *et al.* (2003) | direct exp. | plants | prop. | productivity | 3 | 226 | neutral | — |
| 10 | Dangles & Malmqvist (2004) | obs. | animals | PIE | decomp. | 8 | 240 | negative | dominant species |
| 11 | Mulder *et al.* (2004) | indirect exp. | plants | <sup>2</sup>*E* | productivity | 32 | 1095 | negative | selection, sampling, complementarity, dominant species |
| 12 | Tracy & Sanderson (2004) | obs. | plants | *J*′ | standing biomass | 11 | 0 | positive | — |
| 13 | Wilsey & Polley (2004) | direct exp. | plants | *b* | productivity | 8 | 730 | neutral | — |
| 14 | Mouillot *et al.* (2005) | obs. | animals | *O* | secondary production | 9 | 0 | negative | dominance-resistance |
| 15 | Sagar & Singh (2006) | obs. | plants | *E*<sub>*c*</sub> | standing biomass | 28 | 0 | positive | — |
| 16 | Declerck *et al.* (2007) | indirect exp. | phytopl. | *J*′ | productivity, standing biomass | 17 | 65 | negative | — |
| 17 | Kirwan *et al.* (2007) | direct exp. | plants | Kirwan | productivity | 4 | 730 | positive | — |
| 18 | Mattingly *et al.* (2007) | direct exp. | plants | prop. | productivity | 5 | 120 | positive | complementarity |
| 19 | Polley *et al.* (2007a) | obs. | plants | <sup>2</sup>*E* | temporal stability | 35 | 1825 | species-dependent | mass-ratio, dominant species |
| 20 | Polley *et al.* (2007b) | direct exp. | plants | prop. | productivity | 2 | 150 | species-dependent | complementarity |
| 21 | Isbell *et al.* (2008) | direct exp. | plants | <sup>2</sup>*E* | productivity | 4 | 1095 | neutral | — |
| 22 | McKie *et al.* (2008) | direct exp. | animals | prop. | decomp., secondary production | 3 | 21 | species-dependent | complementarity, facilitation, dominant species |
| 23 | Chalcraft *et al.* (2009) | obs. | plants | <sup>2</sup>*E* | productivity | 17 | 0 | variable | — |
| 24 | Dickson & Wilsey (2009) | direct exp. | plants | <sup>2</sup>*E*, *b* | decomp. | 4 | 336 | variable | — |
| 25 | Isbell *et al.* (2009) | direct exp. | plants | *b* | temporal stability | 8 | 2920 | neutral | — |
| 26 | Nyfeler *et al.* (2009) | direct exp. | plants | prop. | productivity | 4 | 1095 | positive | complementarity, facilitation |
| 27 | Swan *et al.* (2009) | direct exp. | plants | prop. | decomp. | 4 | 142 | variable | dominant species |
| 28 | Wittebolle *et al.* (2009) | direct exp. | bacteria | *G* | nutrient cycling | 18 | 1 | positive | — |
| 29 | Cerabolini *et al.* (2010) | obs. | plants | <sup>2</sup>*E* | productivity | 18 | 0 | positive | mass-ratio |
| 30 | Crowder *et al.* (2010) | direct exp. | animals | *J*′ | pest control | 4 | 31 | positive | complementarity |
| 31 | Dimitrakopoulos (2010) | direct exp. | plants | <sup>2</sup>*E* | decomp. | 6 | 90 | positive | facilitation, niche differentiation |
| 32 | Ward *et al.* (2010) | direct exp. | plants | <sup>2</sup>*E* | decomp. | 3 | 307 | positive | niche differentiation |
| 33 | Assaf (2011) | obs. | plants | <sup>2</sup>*E* | productivity | 23 | 0 | variable | — |
| 34 | Bradford (2011) | obs. | plants | *J*′ | productivity, temporal stability | 4 | 7300 | positive | — |
| 35 | Gamfeldt & Hillebrand (2011) | indirect exp. | phytopl. | *J*′ | standing biomass, resource use efficiency | 5 | 31 | neutral | — |
| 36 | Hillebrand & Lehmpfuhl (2011) | indirect exp. | phytopl. | *J*′ | resource use efficiency | 5 | 21 | variable | dominant species, niche differentiation |
| 37 | Lamb *et al.* (2011) | direct exp. | plants | *E*<sub>var</sub> | nutrient cycling | 8 | 120 | variable | complementarity |
| 38 | Larpkern *et al.* (2011) | obs. | plants | *J*′ | standing biomass | — | 0 | negative | — |
| 39 | Reiss *et al.* (2011) | direct exp. | animals | prop. | decomp., other carbon cycling | 2 | 28 | neutral | — |
| 40 | Lewandowska *et al.* (2012) | indirect exp. | phytopl. | *J*′ | productivity | 23 | 60 | negative | selection, dominant species |
| 41 | Maestre *et al.* (2012) | direct exp. | lichens | *J*′ | multifunc. | 8 | 900 | negative | dominant species |
| 42 | Brassard *et al.* (2013) | obs. | plants | *J*′ | productivity, standing biomass | 5 | 365 | positive | complementarity |
| 43 | Con *et al.* (2013) | obs. | plants | *J*′ | standing biomass | 74 | 0 | negative | — |
| 44 | Finn *et al.* (2013) | direct exp. | plants | Kirwan | productivity | 4 | 1095 | positive | complementarity |
| 45 | Huang *et al.* (2013) | direct exp. | plants | Kirwan | productivity | 4 | 2920 | variable | — |
| 46 | Li *et al.* (2013) | direct exp. | plants | prop. | decomp. | 2 | 240 | species-dependent | dominant species |
| 47 | Philippot *et al.* (2013) | indirect exp. | bacteria | *J*′ | nutrient cycling | 235 | 71 | positive | — |
| 48 | Schmitz *et al.* (2013) | direct exp. | plants | <sup>2</sup>*E* | productivity | 16 | 365 | positive | complementarity |
| 49 | Collet *et al.* (2014) | direct exp. | plants | prop. | productivity | 2 | 4380 | positive | complementarity |
| 50 | Filstrup *et al.* (2014) | obs. | phytopl. | *J*′ | resource use efficiency | 40 | 3285 | negative | dominant species |
| 51 | Lemieux & Cusson (2014) | direct exp. | macroalgae | *J*′ | productivity, respiration | 3 | 113 | neutral | — |
| 52 | Napoleon *et al.* (2014) | obs. | phytopl. | *J*′ | productivity | 33 | 365 | negative | — |
| 53 | Orwin *et al.* (2014) | direct exp. | plants | prop. | productivity, water retention, respiration, nutrient cycling, other carbon cycling | 3 | 420 | positive | complementarity, facilitation |
| 54 | Piñeiro-Guerra *et al.* (2014) | obs. | plants | *J*′ | productivity | 10 | 1490 | neutral | — |
| 55 | Tardy *et al.* (2014) | indirect exp. | bacteria | *J*′ | respiration | 889 | 80 | positive | complementarity, facilitation |
| 56 | Dooley *et al.* (2015) | direct exp. | plants | Kirwan | productivity, multifunc. | 4 | 365 | positive | facilitation |
| 57 | Haig *et al.* (2015) | obs. | bacteria | *J*′ | filter performance | 1500 | 210 | positive | — |
| 58 | Hodapp *et al.* (2015) | obs. | phytopl. | *J*′ | standing biomass, resource use efficiency | 70 | 270 | negative | dominant species |
| 59 | Mensens *et al.* (2015) | indirect exp. | phytopl. | *J*′ | standing biomass, sediment stabilization, other carbon cycling | 4 | 18 | variable | dominant species |
| 60 | Ribas *et al.* (2015) | direct exp. | plants | Kirwan | productivity | 3 | 1460 | positive | — |
| 61 | Wang *et al.* (2015) | direct exp. | plants | <sup>2</sup>*E* | resource use efficiency, productivity | 12 | 884 | positive | complementarity, selection, sampling |
| 62 | Lewandowska *et al.* (2016) | indirect exp. | plants | *J*′ | standing biomass, productivity | — | — | negative | dominant species |
| 63 | Mischkolz *et al.* (2016) | direct exp. | plants | *E*<sub>var</sub>, FEve | productivity | 7 | 84 | neutral | — |
| 64 | Wohlgemuth *et al.* (2016) | direct exp. | animals | *J*′ | particle reworking, bioirrigation, nutrient cycling | 3 | 12 | species-dependent | dominant species |
| 65 | Lehtinen *et al.* (2017) | obs. | phytopl. | *J*′ | standing biomass, resource use efficiency | 50 | 2 | negative | — |
| 66 | Pelletier *et al.* (2017) | obs. | plants | <sup>1</sup>*E*, *J*′, <sup>2</sup>*E* | standing biomass | — | 0 | negative | selection, dominant species |
| 67 | Akatov *et al.* (2018) | obs. | plants | *J*′, *D*<sub>*D*</sub> | productivity | 35 | 0 | neutral | — |
| 68 | Ali *et al.* (2018) | obs. | plants | FEve | standing biomass | — | 0 | variable | mass-ratio, complementarity |
| 69 | Fontana *et al.* (2018) | obs. | phytopl. | *J*′, FEve | standing biomass, resource use efficiency | — | 730 | variable | niche differentiation, dominant species |
| 70 | Fotis *et al.* (2018) | obs. | plants | *J*′ | standing biomass | 18 | 0 | negative | mass-ratio |
| 71 | Maron *et al.* (2018) | indirect exp. | bacteria | *J*′ | respiration | 659 | 60 | positive | — |
| 72 | Maynard *et al.* (2018) | indirect exp. | fungi | *J*′ | decomp., respiration | 123 | 730 | variable | facilitation |
| 73 | Filstrup *et al.* (2019) | obs. | phytopl. | *J*′ | resource use efficiency | 41 | 0 | negative | selection |
| 74 | Li *et al.* (2019) | obs. | plants | *J*′ | productivity | 35 | 0 | variable | sampling |
| 75 | Maureaud *et al.* (2019) | obs. | animals | <sup>2</sup>*E* | secondary production | 44 | 0 | negative | selection, dominant species |
| 76 | Passy & Larson (2019) | indirect exp. | macroalgae | *J*′ | standing biomass | 90 | 42 | variable | selection, complementarity |
| 77 | Sonkoly *et al.* (2019) | direct exp. | plants | *J*′, FEve | productivity | 52 | 942 | negative | mass-ratio, sampling |
| 78 | Stavert *et al.* (2019) | direct exp. | plants | prop. | pollination | 7 | 62 | species-dependent | complementarity |
| 79 | Otero *et al.* (2020) | obs. | phytopl. | *J*′, FEve | resource use efficiency | 43 | 10220 | negative | selection, dominant species |
| 80 | Torresan *et al.* (2020) | obs. | plants | *J*′ | productivity | 3 | 22995 | negative | dominant species |
| 81 | Eger *et al.* (2021) | obs. | animals | FEve | secondary production | 23 | 0 | negative | mass-ratio |
| 82 | Le Bagousse-Pinguet *et al.* (2021) | direct exp. | plants | FEve | multifunc. | 15 | 88 | positive | niche differentiation, facilitation |
| 83 | Ma *et al.* (2021) | obs. | plants | *J*′, <sup>1</sup>*E*, <sup>2</sup>*E* | productivity | 17 | 0 | neutral | dominant species |
| 84 | Wang *et al.* (2021) | direct exp. | plants | prop. | drought resistance | 8 | 173 | positive | complementarity |
| 85 | Zhang *et al.* (2021) | obs. | bacteria | *J*′ | multifunc. | 8800 | 0 | negative | dominant species |
| 86 | Cheng *et al.* (2022) | obs. | plants | *J*′ | productivity | 30 | 0 | negative | dominant species |
| 87 | Clare *et al.* (2022) | obs. | animals | *J*′ | secondary production | 118 | 0 | negative | dominant species |
| 88 | Estrada-Villegas *et al.* (2022) | obs. | animals | *J*′, <sup>2</sup>*E*, <sup>1</sup>*E* | secondary production | — | 0 | negative | — |
| 89 | García *et al.* (2022) | indirect exp. | bacteria | *J*′ | secondary production | 8 | 7 | positive | niche differentiation |
| 90 | Lee *et al.* (2022) | obs. | plants | *J*′ | standing biomass | 14 | 0 | negative | mass-ratio |
| 91 | Ma *et al.* (2024b) | obs. | plants | *J*′ | productivity | 250 | 1825 | variable | — |
| 92 | Ma *et al.* (2022) | obs. | plants | *J*′, <sup>1</sup>*E*, *E*<sub>1−*D*</sub>, FEve | productivity | 19 | 0 | variable | mass-ratio, complementarity |
| 93 | Rideout *et al.* (2022) | obs. | animals | FEve | decomp. | 63 | 21 | neutral | — |
| 94 | Shovon *et al.* (2022) | direct exp. | plants | Kirwan | standing biomass, productivity | 4 | 5475 | variable | complementarity, dominant species |
| 95 | Wu *et al.* (2022) | obs. | phytopl. | *J*′ | productivity | 40 | 270 | negative | — |
| 96 | Dou *et al.* (2023) | obs. | plants | *J*′ | productivity | 19 | 0 | variable | complementarity |
| 97 | Hordijk *et al.* (2023) | obs. | plants | <sup>1</sup>*E*, *J*′, <sup>2</sup>*E*, *E*<sub>var</sub>, PIE, *E*<sub>*Q*</sub>, Heip | productivity | 380 | 0 | variable | mass-ratio |
| 98 | Lecoq *et al.* (2023) | obs. | plants | FEve | productivity, temporal stability | 57 | 730 | positive | complementarity |
| 99 | Lisner *et al.* (2023) | indirect exp. | plants | <sup>2</sup>*E*, prop. | productivity | 12 | 1460 | species-dependent | mass-ratio, selection |
| 100 | Liu *et al.* (2023) | obs. | phytopl. | *J*′ | standing biomass | 38 | 0 | negative | selection |
| 101 | Ma *et al.* (2023) | indirect exp. | plants | FEve | productivity | 3 | 56 | negative | mass-ratio, complementarity |
| 102 | Mancuso *et al.* (2023) | indirect exp. | macroalgae | *J*′ | respiration | 15 | 32 | negative | functional redundancy |
| 103 | Ondei *et al.* (2023) | obs. | plants | *J*′ | standing biomass | 572 | 0 | variable | — |
| 104 | St-Gelais *et al.* (2023) | obs. | animals | FEve | secondary production | 13 | 730 | negative | mass-ratio, selection |
| 105 | Xu *et al.* (2023) | obs. | phytopl. | <sup>2</sup>*E* | resource use efficiency | 64 | 365 | negative | dominant species |
| 106 | Zheng *et al.* (2023) | obs. | plants | FEve | standing biomass, productivity | — | 0 | variable | complementarity |
| 107 | Fan *et al.* (2024) | direct exp. | plants | *J*′ | decomp. | 3 | 127 | positive | complementarity |
| 108 | Ma *et al.* (2024a) | obs. | phytopl. | *J*′, FEve | resource use efficiency | — | 365 | negative | selection, dominant species |
| 109 | Mei *et al.* (2024) | direct exp. | animals | *J*′ | pest control | 4 | 109 | positive | dominant species |
| 110 | Padilla-Martínez *et al.* (2024) | obs. | plants | Heip | productivity | 15 | 1825 | negative | — |
| 111 | Shinfuku *et al.* (2024) | indirect exp. | bacteria | *J*′ | multifunc. | 1400 | 96 | neutral | — |
| 112 | Tang *et al.* (2024) | obs. | phytopl. | *J*′ | resource use efficiency | 68 | 457 | negative | selection |
| 113 | Wang *et al.* (2024) | obs. | animals | *J*′ | secondary production | 120 | 270 | negative | dominant species |
| 114 | Fay *et al.* (2025) | indirect exp. | plants | *J*′ | productivity | — | 5110 | variable | — |
| 115 | Yan *et al.* (2025) | obs. | animals | — | secondary production | — | 0 | negative | — |
| 116 | Zhou *et al.* (2026) | obs. | plants | <sup>1</sup>*E*, <sup>2</sup>*E*, Heip, *E*<sub>var</sub> | multifunc. | 16 | 0 | positive | complementarity |
| 117 | Qin *et al.* (2026) | indirect exp. | phytopl. | *J*′, FEve | resource use efficiency | 46 | 180 | negative | selection |
| 118 | Xu *et al.* (2026) | obs. | plants | <sup>1</sup>*E* | productivity | 33 | 1825 | negative | mass-ratio |

Note.—“Spp.” is the maximum number of species in the richest sample. “Days” gives the interval from manipulation to response measurement in experiments (Fig. 2f), or the timespan of longitudinal measurements in observational studies (not visualized). Abbreviations: obs., observational; exp., experiment; phytopl., phytoplankton; prop., proportion; decomp., decomposition; multifunc., multifunctionality; “dominant species”, identity of the dominant species.

**Table S2.3.** Nonempirical studies of evenness–functioning relationships.

|  | **Study** | **Type** | **Organism** | **Index** | **Function** | **Spp.** | **Days** | **Direction** | **Mechanism** |
|---|---|---|---|---|---|---|---|---|---|
| 1 | Nijs & Roy (2000) | theoretical | plants | *G* | standing biomass | 9 | 50 | positive | sampling |
| 2 | Schwartz *et al.* (2000) | theoretical | plants | *b* | standing biomass | 30 | — | species-dependent | dominant species |
| 3 | Norberg *et al.* (2001) | theoretical | phytopl. | prop. | standing biomass, productivity | 100 | 730 | variable | sampling |
| 4 | Aarssen *et al.* (2003) | conceptual | plants | prop. | standing biomass | — | — | variable | sampling |
| 5 | Hooper *et al.* (2005) | review | multiple | — | productivity | — | — | positive | selection, complementarity, facilitation |
| 6 | Hillebrand *et al.* (2008) | review | plants | — | productivity | — | — | variable | selection, sampling, complementarity, facilitation |
| 7 | Zhang *et al.* (2012) | metaanalysis | plants | *J*′ | productivity | 16 | 0 | positive | niche differentiation, facilitation |
| 8 | Rohr *et al.* (2016) | theoretical | — | *J*′ | standing biomass | 30 | — | species-dependent | dominant species, niche differentiation |
| 9 | Lembrechts *et al.* (2018) | theoretical | plants | *J*′, Heip, <sup>2</sup>*E* | standing biomass | 20 | — | positive | — |
| 10 | Mangolte *et al.* (2022) | theoretical | phytopl. | *J*′ | productivity | 30 | 1825 | variable | — |
| 11 | Schneider *et al.* (2023) | theoretical | plants | FEve | productivity | 4 | 3650 | variable | — |

NOTE.—For theoretical studies, “Organism” gives the taxonomic group motivating the model structure and interpretation; “Days” was coded as the maximum simulation length for studies parameterized with real data or meant to capture the dynamics of specific real-world systems. Abbreviations are the same as in Table S2.2.

## Appendix S3. Simulation methods

We used the model of Wan et al. (2025) to investigate the relation between competitive processes, community structure, and function. Code for the simulations is available in the code repository at https://github.com/joe-wan/evenness-productivity-code/ (10.5281/zenodo.25310646).

### Theoretical derivation

Theoretical derivation.—We summarize the derivation of competition coefficients for this model, given in full by Wan et al. (2025). The specific system of ordinary differential equations for the dynamics of the abundances *N*_*i*_ of *n* species and their single limiting resource *R* is

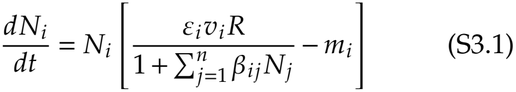

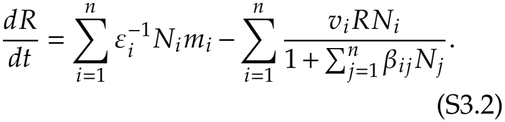

Here, *ε*_*i*_ is species *i*’s resource use efficiency, *v*_*i*_ is its maximum uptake rate, *m*_*i*_ is its mortality rate, and *β*_*ij*_ gives its sensitivity to interference from species *j*, with positive values indicating a negative effect.

#### Reduction of equilibrium conditions

—As we note in the main text and in Wan et al. (2025), this model has a closed resource cycle, where the sum of free resources *R* and those bound in species’ biomass 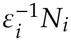 is constant:

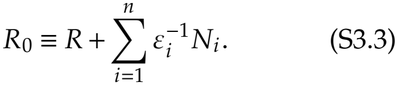

With this definition, we can write *R* as *R*_0_ minus the sum of bound resources, allowing us to eliminate *R* from the system of equations, giving

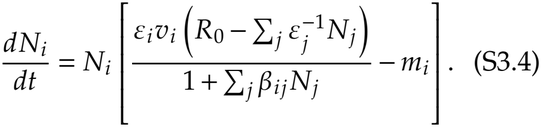

Paralleling the classic derivation of Tilman (1982), the minimum resource level 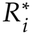 required for species *i* to persist is

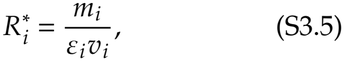

though in this case, 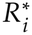 is not necessarily the value of *R* at equilibrium because it does not account for the interference terms. Setting the bracketed term in eq. S3.4 to zero and rearranging shows the equilibrium condition for species *i* to be

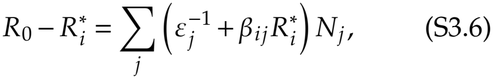

which can be written in terms of an effective competition coefficient *α*_*ij*_ as

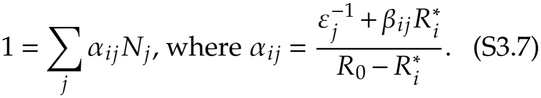

#### Functional coexistence quantities

—For this model, we can calculate the three components of functional coexistence theory. Function, i.e., biomass in isolation, is given by a species’ monoculture equilibrium *K*_*i*_. Setting all abundances *N*_*j*_ to zero except for species *i* in eq. S3.6 gives

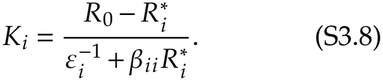

The other two components, niche difference ND and fitness difference FD, are calculated for a given species pair *i* and *j* using logarithms of the classic square-root formulae (Chesson 2000; Johnson et al. 2022),

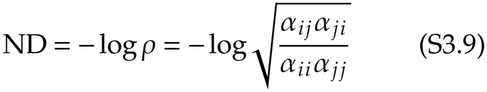

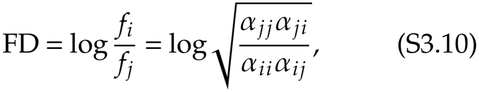

such that positive ND indicates stabilizing niche differences and positive FD indicates a fitness advantage for species *i*.

#### Simulation parameters

As in Wan *et al*. (2025), we changed pairwise interference coefficients *β*_*ij*_ to generate prescribed changes in fitness, function, and the fitness–function relationship. We generated a reference community of *n* = 20 species with a total resource pool of *R*_0_ = 100. Resource uptake, use efficiency, and mortality parameters were drawn from the following distributions: *v*_*i*_ from a log-normal distribution with a mean of 20 and coefficient of variation (i.e., standard deviation divided by mean) of 0.25, *ε*_*i*_ from a beta distribution with mean 0.3 and coefficient of variation 0.3, and *m*_*i*_ from a log-normal distribution with mean 0.25 and coefficient of variation 0.025. Intraspecific interference coefficients *β*_*ii*_ were drawn from a log-normal distribution with mean 250 and coefficient of variation 0.015; interspecific coefficients *β*_*ij*_ (*i* ≠ *j*) were drawn from a log-normal distribution with mean 0.05 and coefficient of variation 0.015. The pseudorandom parameter draws for this reference community are deposited in our code repository. Based on this starting point, we varied the distribution of *β*_*ii*_ and *β*_*ij*_ to generate the desired changes in fitness, function, and the fitness–function relationship by scaling the original distributions of the functional coexistence quantities, as discussed below.

#### Process 1: neutral variation in function

To generate neutral variation in function, we scaled the multiplicative deviations of *K*_*i*_ from its arithmetic mean 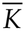 by an exponent *c*_*K*_ to generate a new set of monoculture equilibria 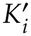:

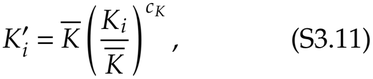

where *c*_*K*_ ranged from 1 (the default value for other simulations) to 2.5. Values of *β*_*ii*_ were back-calculated from the adjusted 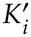 using eq. S3.8, and *β*_*ij*_ were recalculated using eqs. S3.9 and S3.10. Note that this scaling also changed the mean of the monoculture equilibria, 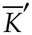 ; however, this did not affect the resulting relationship because total biomass was scaled by the new mean 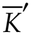

#### Process 2: fitness–function relationship

To generate changes in the fitness–function relationship, we kept *K*_*i*_ fixed and adjusted FD by a term proportional to the difference in monoculture equilibria between species *i* and *j*. This yielded a new fitness difference FD′ for each species pair *i* and *j*:

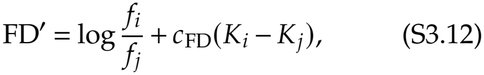

where *c*_FD_ ranged from 0 (the default value for other simulations) to 0.037, corresponding to a change in the fitness–function correlation from corr(Δ*K*,FD) = 0.12 to 0.74 (i.e., stronger competitors tend to have higher function in all cases). We then back-calculated *β*_*ij*_ from the adjusted FD′ using eq. S3.10, while keeping ND constant to maintain the original stabilizing niche differences.

#### Process 3: destabilization

To vary the strength of stabilizing niche differences (i.e., complementarity), we kept *K*_*i*_ fixed and adjusted ND according to

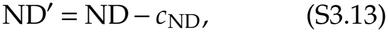

where *c*_ND_ ranged from 0.0 (the default value for other simulations) to 1.03. From the adjusted ND′ and original FD, we back-calculated *β*_*ij*_ using eq. S3.9 to maintain the original fitness differences.

#### Numerical simulations

We simulated the system of ordinary differential equations (eq. S3.1) using the deSolve package in R. Following Wan *et al*. (2025), we used an initial abundance of *N*_*i*_ = 10^−5^ for all species and *t* = 10^6^, increasing simulation time if needed to ensure the final community was near its stable equilibrium. Fig. 5 shows the relationship between evenness ^1^*E*, calculated across the entire pool of *n* = 20 species, and the scaled biomass 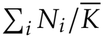.

#### Evenness–productivity trajectories

In Figure 5 in the main text, we calculated Hill’s evenness ^1^*E* using a richness of *n* = 20 species and the equilibrium abundances *N*_*i*_ from the simulations. As the response, we calculated the scaled community productivity by dividing total biomass at equilibrium by the average productivity of all species in monoculture, giving 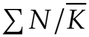. We also repeated this analysis using 11 other evenness metrics as summarized in Appendix S1, following the notation there. We excluded functional evenness, which requires trait information, and the rank–abundance slope, which was never directly calculated as an evenness metric. All other metrics from Table S1.1 were represented. The evenness metric proposed by Kirwan *et al*. (2007) is identical to the 1 − *D* form of Simpson evenness, *E*_1−*D*_ (Smith & Wilson 1996), so these were represented by a single metric. The Gini index *G* decreases with evenness, so we calculated 1 − *G*, which is listed separately as Camargo (1992)’s evenness, *E*^′^. Berger–Parker’s *D*_*D*_ is a measure of dominance, so we calculated its complement 1 − *D*_*D*_. In total, we compared 12 sets of evenness–productivity trajectories calculated with these metrics, as shown in Fig. S3.1. Though the relative positions of the final points of the three processes differed, the direction of the evenness–productivity relationship was consistent across all metrics: process 1 showed a neutral relationship, process 2 a negative relationship, and process 3 a positive relationship.

**Figure S3.1.**
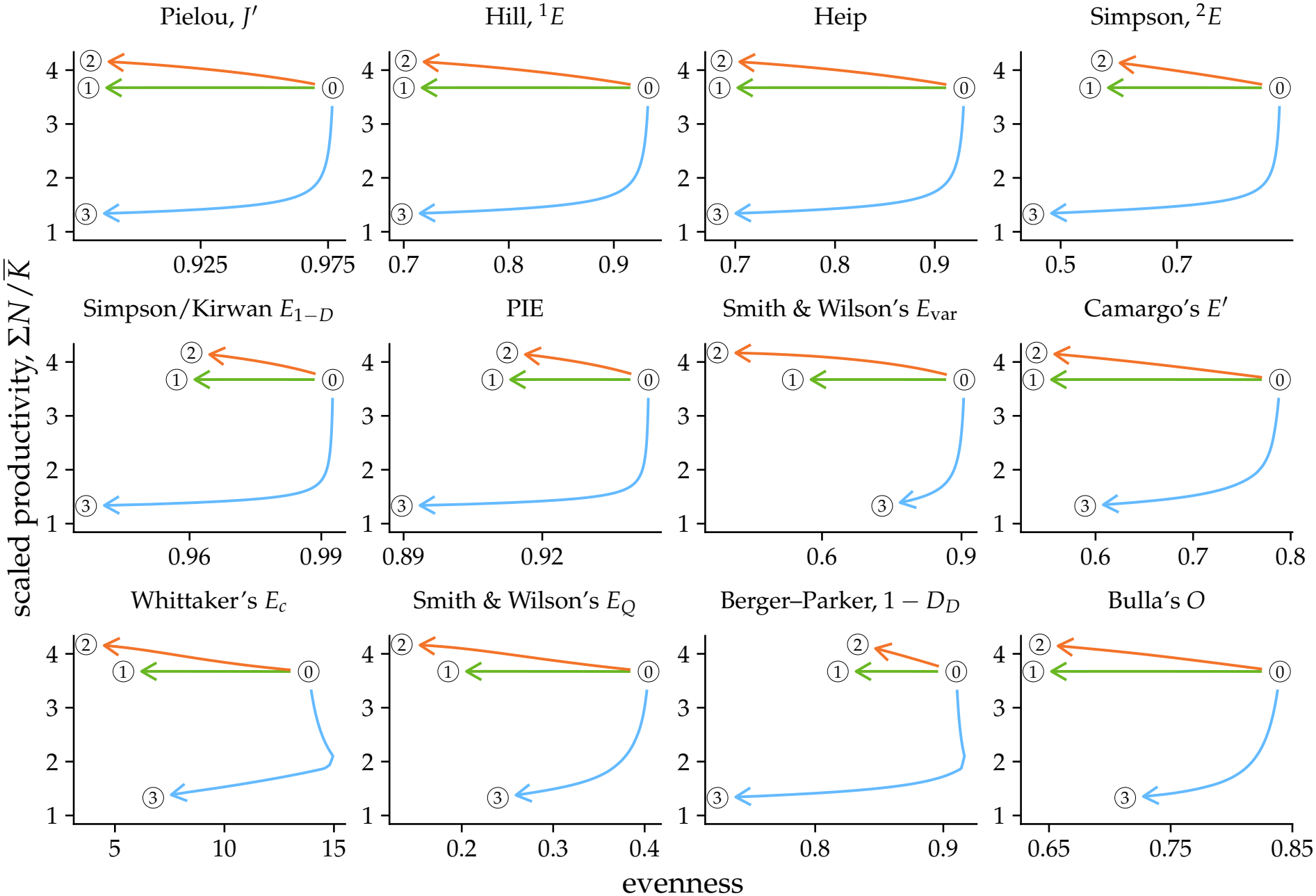
Comparing simulation results across 12 evenness metrics. As in Fig. 5 of the main text, we show how three processes (points 1–3) applied to the same reference community (point 0) create different evenness–productivity relationships. In each panel, the *x*-axis is the value of the particular evenness metric (usually, but not always, bounded between 0 and 1), and the *y*-axis is the total scaled productivity at equilibrium 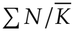.

## Appendix S4. Grassland case study methods

Using data from the Wageningen grassland biodiversity experiment, we analyzed evenness–productivity relationships over 11 annual biomass harvests (Box 4). Code for the analysis, as well as input evenness, productivity, and interaction coefficient data, is available in the repository at https://github.com/joe-wan/evenness-productivity-code/ (10.5281/zenodo.25310646).

**Table S4.1.** Species list.

|  | **Species** | **Family** |
|---|---|---|
| 1 | *Agrostis capillaris* L. | Poaceae |
| 2 | *Anthoxanthum odoratum* L. | Poaceae |
| 3 | *Centaurea jacea* L. | Asteraceae |
| 4 | *Festuca rubra* L. | Poaceae |
| 5 | *Holcus lanatus* L. | Poaceae |
| 6 | *Leucanthemum vulgare* Lam. | Asteraceae |
| 7 | *Plantago lanceolata* L. | Plantaginaceae |
| 8 | *Rumex acetosa* L. | Polygonaceae |

### S4.1. Experiment

From 2000 onwards, van Ruijven & Berendse (2003) established a grassland biodiversity experiment with 102 plots in a former arable field in Wageningen, the Netherlands, each measuring 1 m^2^. A total of 102 experimental plots were planted in spring 2000 with monocultures and mixtures of 2, 4, or 8 species from a pool of 8 perennial C_3_ species, comprising 4 grasses and 4 non-leguminous forbs (Table S4.1). Species composition was maintained by monthly weeding (van Ruijven & Berendse 2005). In August 2000 and annually thereafter, aboveground biomass in the central 60 × 60 cm of each plot was clipped, sorted by species, dried, and weighed (van Ruijven & Berendse 2005, 2009). In total, we used data from 11 annual harvests (2000–2010, i.e., years 1–11 in Fig. 6a). This supplements previous work on biomass dynamics in this experiment, including an initial analysis of the 2001 harvest (van Ruijven & Berendse 2003) as well as longitudinal studies spanning 4 (van Ruijven & Berendse 2005), 8 (van Ruijven & Berendse 2009), or all 11 harvests (van Ruijven et al. 2020; Wright et al. 2021). Additional work has focused on processes including invasion (van Ruijven *et al*. 2003), drought recovery (van Ruijven & Berendse 2010), and soil dynamics (Cong et al. 2014, 2015; Mommer *et al*. 2018). Nonetheless, our reanalysis is the first to focus on evenness–productivity relationships in the long-term experiment.

#### S4.2. Evenness–productivity relationships

In Figs. 6a and 6b, we analyze yearly evenness–productivity relationships. Using the 48 monoculture plots in the experiment, we calculated the monoculture yield for a given year as the average of *n* = 6 replicates for each species. Raw biomasses from the harvested area (0.36 m^2^ in each plot) were converted to biomass densities in g/m^2^, the unit of abundance used for all subsequent calculations. Productivity was calculated as total aboveground biomass from a given harvest, scaled by the average monoculture yield (from the same year) of the species in that plot (Σ_*i*_ *N*_*i*_/(Σ_*i*_ *K*_*i*_/*S*)). Hill’s evenness (^1^*E*, eq. B1.2) was computed using the same biomasses and the number of initially planted species as richness *S*. We performed a separate ordinary least-squares linear regression for each year with ^1^*E* as the predictor and scaled productivity as the response variable. Fig. 6a shows the resulting slopes for each year of the experiment with 95% confidence intervals and *p*-values from two-sided *t*-tests, while Fig. 6b shows the data and linear fit for the final year of the experiment.

##### Comparing evenness metrics

Figures S4.2 and S4.3 compare the yearly slopes and final-year relationships, respectively, across the twelve evenness metrics (see Appendix S1 for their definitions and Appendix S3, under “Evenness–productivity trajectories,” for details on their selection). Though outcomes vary, we conclude that most metrics are consistent, with a negative relationship in the first year, a phase with no significant relationship, and a decline to a significant negative relationship in the final year(s) of the experiment. The exceptions are a few indices which appear to be over-sensitive to certain abundances in a way that produces outliers (*E*_1−*D*_, *E*_*c*_, *E*_*Q*_), as well as two indices which are not strictly evenness indices: PIE, a measure of diversity, and 1 − *D*_*D*_, a measure of dominance which we inverted.

#### S4.3. Fitting a Ricker model to estimate species interactions

To fit the Ricker model to the time series of species abundances, we calculated the log ratio between species’ harvested biomass in consecutive years, log *N*_*i*_(*t* + 1)/*N*_*i*_(*t*), for each plot. For each focal species *i*, we then used data from all years to fit a linear model

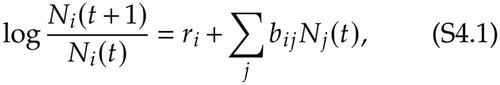

and calculated the competition coefficients as *α*_*ij*_ = −*b*_*ij*_/*r*_*i*_ (where the subscript *ij* indicates species *i*’s sensitivity to species *j*). Written in matrix form, with rows and columns corresponding to the species indices in Table S4.1, the competition coefficient matrix **A** (such that (**A**)_*ij*_ = *α*_*ij*_) and associated intrinsic growth rates 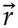 are given by

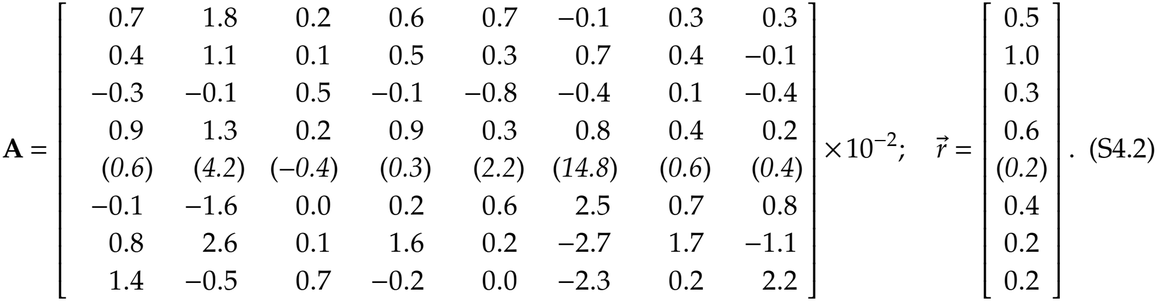

The units of **A**’s elements are inverse abundance (hence, m^2^ g^−1^), and 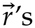 elements are dimensionless, giving the intrinsic logarithmic growth rates between years.

##### Constrained fit

One species, *Holcus lanatus*, yielded a fit with a negative self-interaction coefficient, *α*_*ii*_. This likely reflects the transient dynamics of this species, which initially dominated plots but rapidly declined to extremely low abundances. Our main text analysis (Fig. 6c) excludes this species, but to check the robustness of our findings we also re-fit this species with an alternative approach. These new parameters are indicated by the parenthesized italic values in the fifth row of **A** and 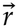 in eq. S4.2. To do so, we estimated *K*_*i*_ as the mean biomass of *H. lanatus* across its six monoculture plots in 2010 and derived *α*_*ii*_ = 1/*K*_*i*_. We then fit the remaining unknown from the annual growth rate data by taking *r*_*i*_ to be the coefficient of the predictor 1 − *N*_*i*_/*K*_*i*_ and derived the interspecific competition coefficients *α*_*ij*_ (for *j* ≠ *i*) using the coefficients of the heterospecific abundance predictors, taking *α*_*ij*_ = −*b*_*ij*_/*r*_*i*_ as before. Repeating the pairwise analysis of fitness and productivity differences with the alternative *H. lanatus* fit (Fig. S4.1; *p* = 0.024) still yielded a significant positive relationship, suggesting our findings are robust to the exclusion of this species.

**Figure S4.1.**
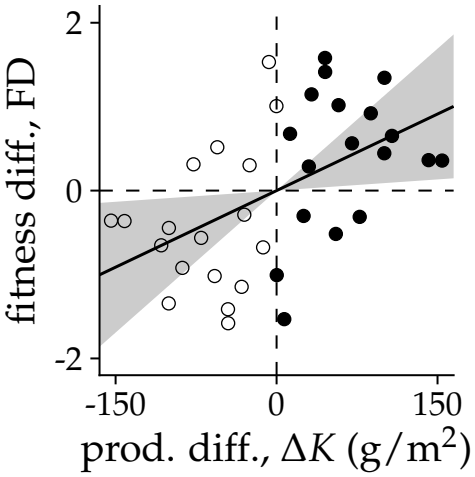
Productivity–fitness relationship with H. lanatus included. We plot productivity difference (Δ*K* = *K*_*i*_ − *K*_*j*_, *x*-axis) and pairwise fitness difference FD = log *f*_*i*_ / *f*_*j*_ (*y*-axis) for all species pairs where the latter is defined, using the alternative fit for *H. lanatus*. For visualization purposes, each species pair is shown twice, but *p*-values and 95% confidence intervals (shading) reflect zero-intercept regression for positive Δ*K* direction only.

**Figure S4.2.**
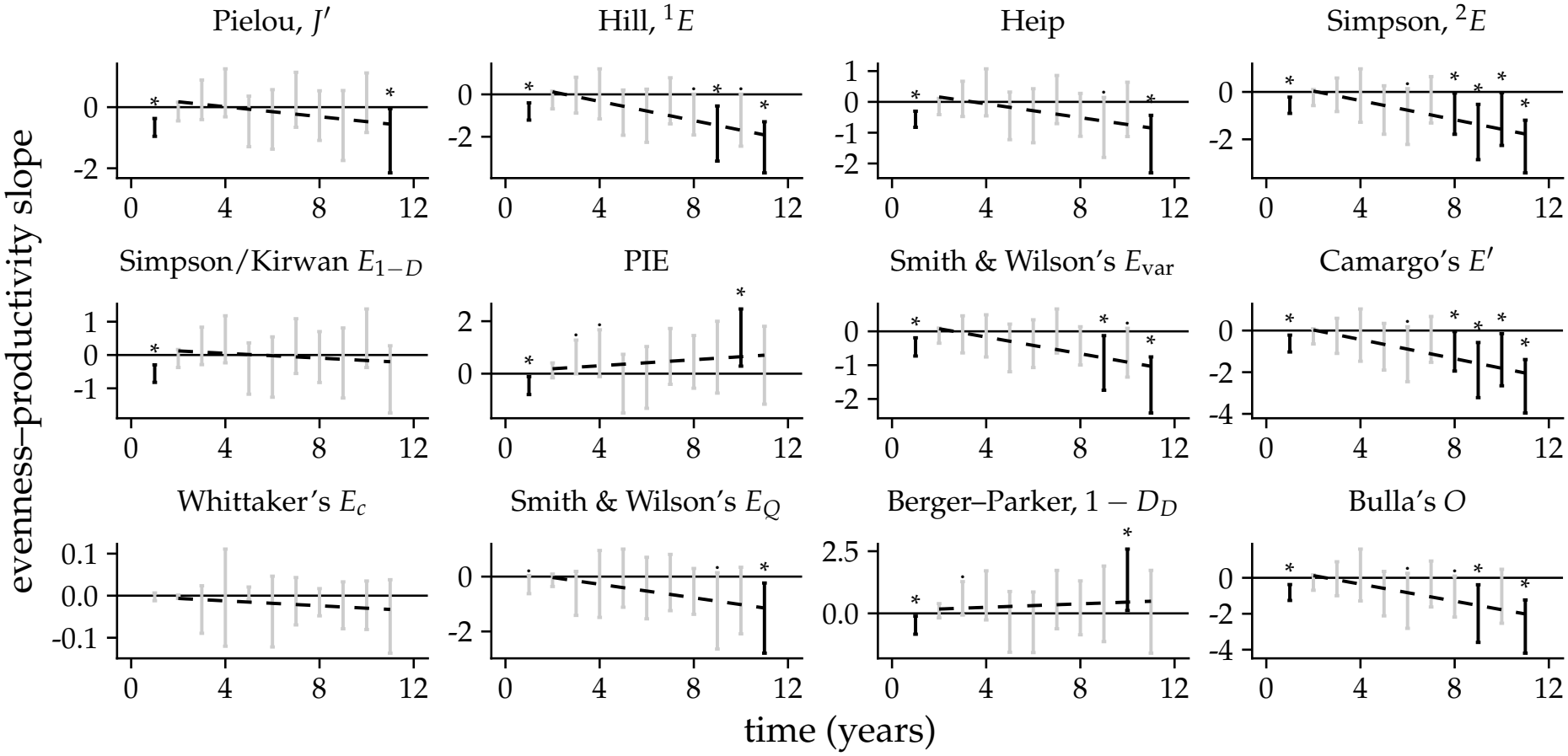
Evenness–productivity relationship over time for different indices. For twelve evenness metrics, we plot the slope (bars: 95% confidence interval) of the relationship between evenness and scaled productivity for biomass harvested in each year of the experiment, matching Fig. 6a in the main text. Symbols indicate significant (asterisks: *p* < 0.05) or near-significant (dots: *p* < 0.1) relationships; the dashed line visually indicates the trend between years 2 and 11.

**Figure S4.3.**
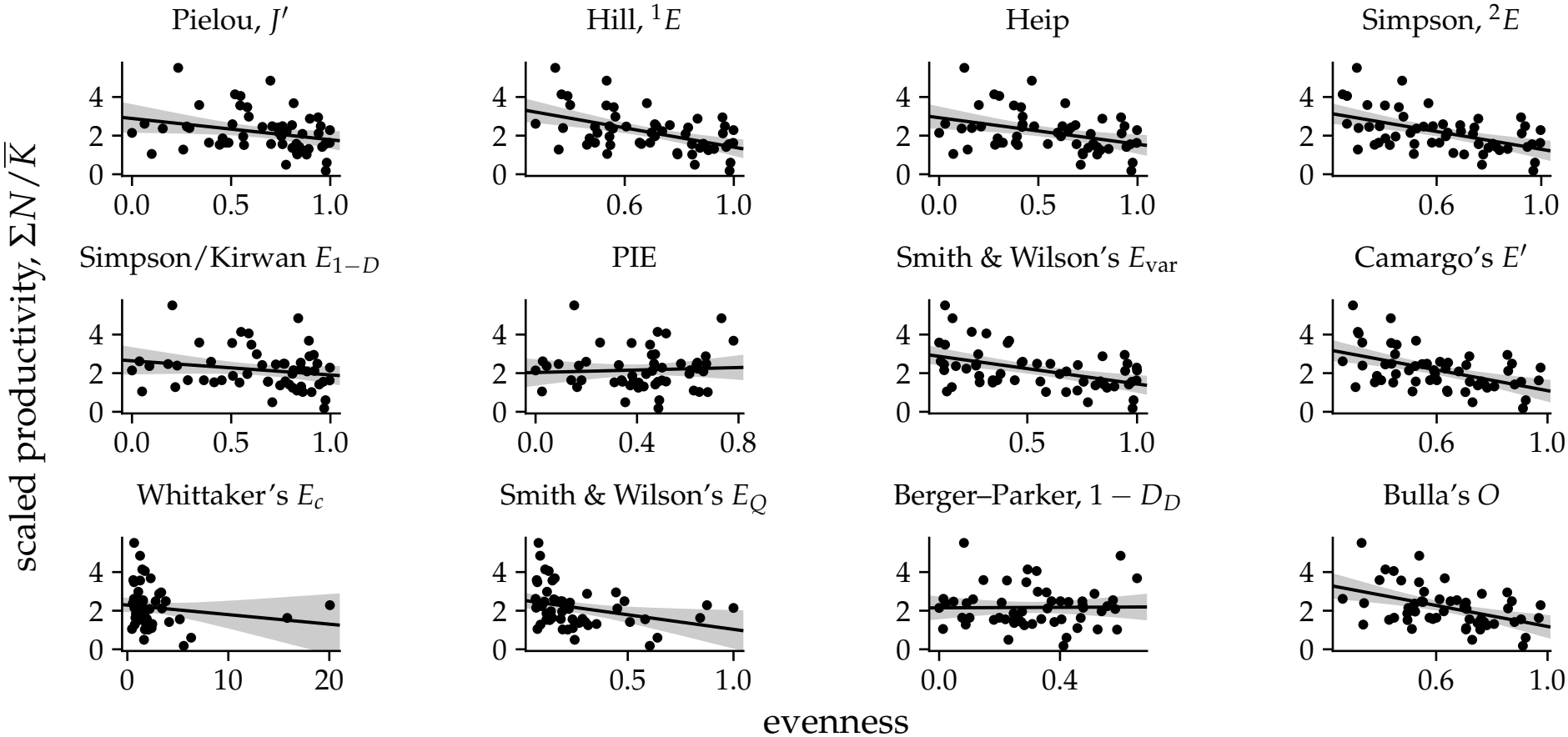
Final evenness–productivity relationship for different indices. Each panel shows the relationship between evenness and scaled productivity in the final year of the experiment, matching Fig. 6b in the main text. The *x*-axis shows the value of the evenness metric (usually, but not always, bounded between 0 and 1), while the *y*-axis shows productivity scaled by the average monoculture yield of planted species (for the same year). Solid line is the least-squares linear regression fit, with shading indicating the 95% confidence interval.

